# Identification of genes that predict T cell receptor activation in single cells

**DOI:** 10.64898/2026.12.08.770043

**Authors:** Mae Woods, Sandhya Sharma, Paul Shafer, Noah Crooks, Rafael Fracasso, Andres Mosquera, Valentina Hoyos, Malcolm Brenner, Cliona Rooney

## Abstract

Tumor antigen (TA)-specific T cells are promising for cancer treatment, but their selective expansion is limited by the low frequency of circulating precursors, tumor-induced dysfunction, and outgrowth of antigen-irrelevant bystander cells. Recombinant expression of TA-specific T-cell receptors (TCRs) could overcome this problem and facilitate the availability of antigen-directed therapies, but identifying rare, functional TCR clonotypes within polyclonal populations remains challenging. To develop a transcriptional approach for identifying antigen-responsive TCRs, we performed paired single-cell RNA and TCR sequencing of *in vitro*-expanded T cells with specificity for both Epstein–Barr virus (EBV) and cytomegalovirus (CMV), stimulated separately with CMV or EBV antigens. This “patchy stimulation” model enabled comparison of computational methods for assigning antigen responsiveness to individual clonotypes. IFN-γ transcript expression alone showed limited specificity and sensitivity because of variable baseline expression, bystander activation, and the small size of many clonotypes. Unsupervised dimension reduction and clone-level differential-expression approaches were also strongly influenced by clonotype abundance and global transcriptional programs. We therefore developed a multigene TCR activation response score (TAS) derived from coordinated early (3-hour)-response gene expression. The TAS identified candidate antigen-responsive clonotypes, including low-frequency clonotypes that could not be evaluated reliably using conventional clone-level statistical methods. When applied to T-cell populations expanded against viral, tumor-associated, and neo-antigens, the score more accurately prioritized functionally reactive recombinant TCRs than IFN-γ expression alone and the TAS correlated with functional avidity in the TCRs tested. These findings support the use of coordinated transcriptional activation signatures, rather than individual response genes, to nominate rare antigen-responsive TCRs from polyclonal T-cell populations for subsequent functional validation.

## INTRODUCTION

Human tumors are genetically heterogeneous, antigen expression is dynamic during disease progression and immune escape, and tumor antigens are presented by highly diverse HLA alleles. Hence, effective TCR-based therapies for solid tumors will likely require identification of multiple TCRs with different specificities and avidities, but identifying therapeutically useful TCRs remains a major challenge [1–3]. Tumor-infiltrating lymphocytes (TILs) provide an enriched source of tumor antigen (TA)-specific T cells for TCR discovery, but many tumors are surgically inaccessible, immunologically “cold,” or contain relatively few tumor-reactive lymphocytes despite abundant T-cell infiltration [4–5]. Alternatively, TA-specific T cells can be isolated from peripheral blood, but they are typically present at very low frequency and may remain naïve or become functionally impaired by chronic antigen exposure within the immunosuppressive tumor microenvironment. Although potent antigen stimulation combined with cytokines can expand these rare populations *ex vivo*, such culture conditions also promote substantial outgrowth of bystander T cells lacking the desired specificity [6–10]. As a result, identifying therapeutically relevant TCRs within highly polyclonal cell populations remains a major bottleneck for TCR-based immunotherapy.

Several approaches have been developed to enrich or identify antigen-specific T cells. Peptide-MHC multimers can isolate T cells with known epitope specificity and HLA restriction but cannot be applied to unknown targets or diverse HLA backgrounds. Functional assays based on induction of activation markers or inflammatory cytokines following antigen stimulation provide a broader strategy but often lack sufficient sensitivity and specificity, particularly for rare clonotypes and T cells with lower functional avidity. Yet these populations may be critical for durable anti-tumor immunity by recognizing heterogeneous or evolving patterns of tumor antigen expression [10–12].

The combination of single-cell RNA sequencing (scRNA-seq) with paired TCR sequencing offers the opportunity to identify tumor antigen specific TCRs at the single cell level and may provide a means of identifying TCRs with low frequency and/or affinity, which could facilitate the identification of TA-specific TCRs [13–14]. However, accurately distinguishing true antigen-driven activation from nonspecific transcriptional responses remains challenging. Multiple computational approaches have been proposed, including the use of canonical activation markers, differential gene expression, clonotype-based analyses, and unsupervised clustering, but their relative performance for identifying antigen-specific TCRs has not been systematically evaluated.

Here, we used multi-virus specific T-cell (MVST) lines [15–16] stimulated with individual Epstein-Barr virus (EBV) or cytomegalovirus (CMV) antigens as a controlled model in which antigen specificity could be independently validated. We systematically compared existing approaches for identifying antigen-specific TCRs from scRNA-seq data and used these analyses to develop a TCR activation-response score (TAS) based on coordinated TCR-induced gene expression. Finally, we evaluated whether this strategy could be extended to identify and prioritize low-frequency tumor antigen-specific TCRs generated against clinically relevant cancer antigens.

## RESULTS

### 1. Single-cell IFN-γ expression falsely predicts specificity

MVSTs were generated by stimulation with overlapping peptide libraries (pepmixes) representing antigens from EBV, CMV, adenovirus (AdV) and BK virus, in the presence of cytokines (IL-7 and IL-15) over 18 days, followed by cryopreservation for analysis. These “polyantigen”-specific T-cells provided a model for patchy stimulation using separate pepmixes from each virus to identify a subset of specific TCRs within a bulk population (**Figure 1a**). The antigen specificity of the MVSTs as measured in a quantitative IFN-γ ELISpot assay indicated that 2.96% and 0.21% (2961 and 212 spot forming cells (SFCs) per 10^5^ MVSTs) were specific for CMV and EBV respectively, (**Figure 1b, Supplementary Figure 1a)** while BKV and AdV responses were indistinguishable from the control. To identify activated clonotypes by scRNAseq, the MVSTs were thawed, rested overnight in low dose IL-2 to maintain viability and then stimulated separately with CMV and EBV pepmixes. Since IFN-γ mRNA peaks 3 hours following TCR stimulation [17], we harvested MVSTs for scRNAseq at 3 and 6 hours after stimulation. However, we observed variable, low-level IFN-γ mRNA expression even in unstimulated cells; therefore, cells were labeled as “responsive” only if their transformed IFN-γ counts were higher than the 97.5th percentile of that in unstimulated controls. (**Figure 1c, Supplementary Note 1**). Using this cutoff, the ratio of CMV to EBV specific cells was greater than 5, in approximate agreement with the ELISpot assay. scRNAseq attributed 45.4% of the product to CMV pepmix responsive cells and 3% of the product to EBV pepmix responsive cells at 3 hours after stimulation. This apparent increased sensitivity compared to the ELISpot assay was unsurprising, since the ELISpot underestimates the true frequency of T-cells by at least one log [10]. Both ELISpot and scRNAseq predicted a CD8 EBV response and mixed CD4 and CD8 CMV response (**Supplementary Figure 1a-c, Supplementary Note 1**). Since AdV and BK virus reactivity was also undetectable by scRNAseq compared to the control at 3 hours post stimulation, we discounted these specificities from our analysis (**Supplementary Figure 1a)**.

**Figure 1:**
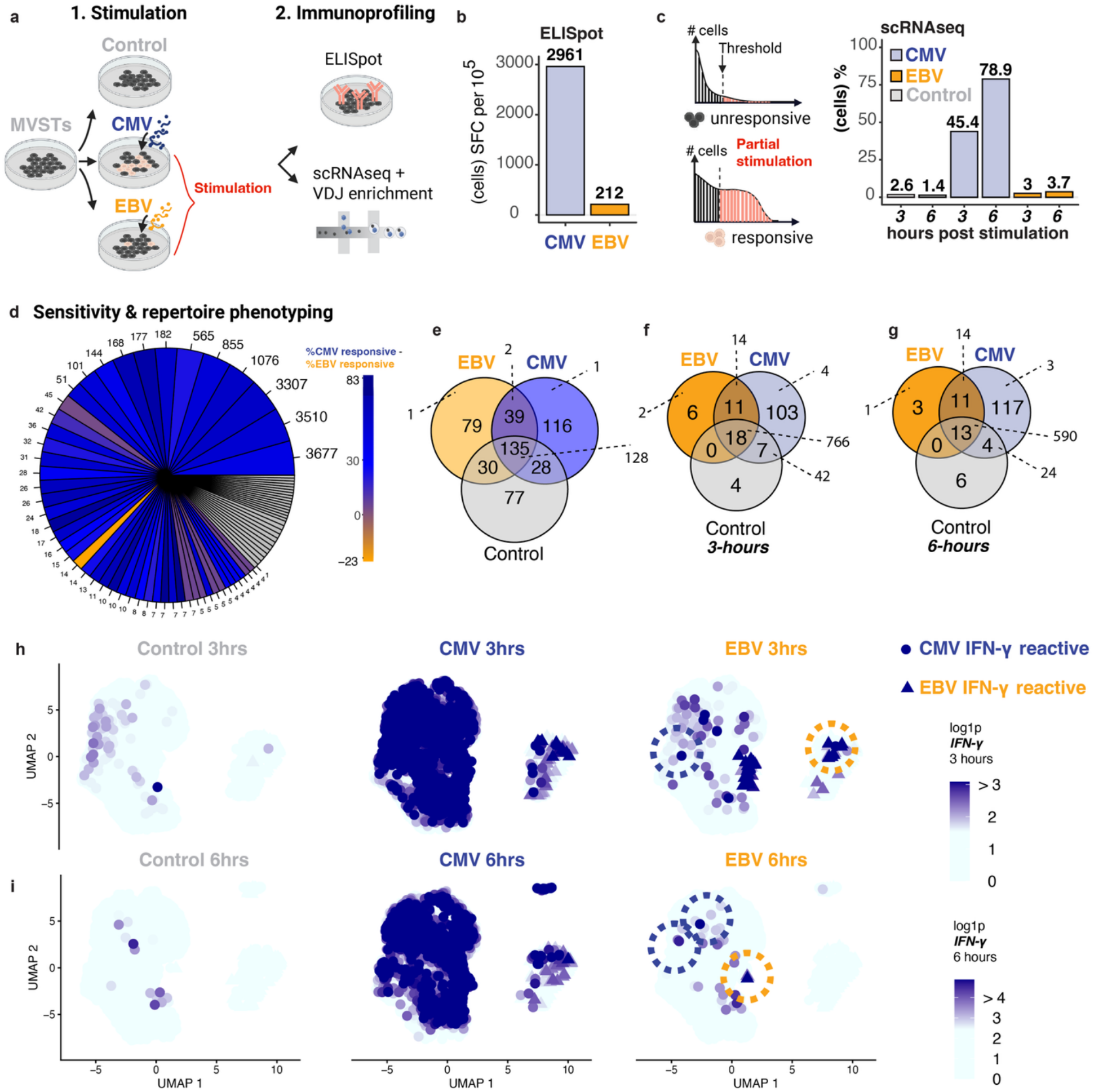
Reliance on single gene expression erroneously predicts TCR specificity. a) Cartoon illustrating our model for patchy stimulation. MVSTs are stimulated with CMV or EBV pepmixes, then sequenced. A threshold number of transcripts per cell is set with an unstimulated control. b) Specificity of the MVST product was determined by IFN-γ ELISpot. c) Specificity of the MVST product as determined by the percentage of cells in each sample at 3- and 6-hours after stimulation with IFN-γ expression greater than 97.5% of the control IFN-γ expression. d) Pie chart showing the difference in the percentage of CMV to EBV responsive cells per clonotype. e) Number of unique clonotypes shared between the samples stimulated with EBV or CMV peptides or unstimulated. f) Number of unique clonotypes labelled as specific using IFN-γ only at 3-hours after stimulation. g) Number of unique clonotypes labelled as specific using IFN-γ only at 6-hours after stimulation. h) UMAP of the integrated control and 3-hour scRNAseq data, showing the largest 4 clonotypes that are both CD4 and CMV specific, and the highest frequency CD8 clonotypes (6,15,16 and 29) only. Cells are colored by their log1p normalized IFN-γ expression. Yellow dashed rings highlight CD8 cells in clonotypes that appear cross reactive with EBV and blue dashed rings highlight CD4 cells in clonotypes classified as CMV specific. i) UMAP of the integrated control and 6-hour scRNAseq data, showing the largest 4 clonotypes that are both CD4 and CMV specific, and the highest frequency CD8 clonotypes (6,15,16 and 29) only. Cells are colored by their log1p normalized IFN-γ intensity. Yellow dashed rings highlight CD8 cells in clonotypes that appear cross reactive with EBV and blue dashed rings highlight CD4 cells in clonotypes classified as CMV specific.

To predict the specificity of individual TCRs, we identified clonotypes based on their TCR variable nucleotide sequences. A mean of 10,956 cells was sequenced for each sample and in total, we identified 504 clonotypes across all samples (including the 3-and 6-hour timepoints) (**Figure 1d, e**). Even though derived from the same MVST product, only 135 clonotypes were shared between unstimulated, CMV- and EBV-stimulated samples (**Figure 1e**), with the majority of clonotypes (272) detected in only a single sample (53.97% of the total number of clonotypes), illustrating the broad TCR diversity of MVSTs.

Clonotypes were initially classified as specific to the stimulating antigen if they contained at least one responsive cell at 3 hours after stimulation. However, the expression of IFN-γ transcripts in 2.5% of unstimulated cells resulted in a high frequency of clonotypes appearing non-specific (**Figure 1f, Supplementary Figure 1d**). Indeed, all of the 10 largest clonotypes (with average size ranging from 106 to 3036 cells), contained “responsive” cells at the 3-hour timepoint in both stimulated and unstimulated cells. While 103 clonotypes were reactive only with CMV, only 6 were predicted to be EBV-specific, and IFN-γ expression in small clonotypes (< 4 cells), could have been specific or background (**Figure 1f**). At the 6-hour timepoint, 117 CMV and 3 EBV specific clonotypes were identified by prediction, but all other reactive clonotypes were predicted to be cross reactive or were reactive in the unstimulated sample.

To refine our classification strategy, we next used the percentage of responsive cells within each clonotype to predict TCR specificity. We classified clonotypes as specific to the stimulating antigen if at least 20% of their cells were responsive at the 3-hour timepoint. However, this 20% threshold could only be used for clonotypes containing at least 10 cells and the majority (461 of 504) of clonotypes comprised 5 cells or less. Based on this classification, the 4 largest clonotypes were CD4+ with CMV reactivity, but CD8+ clonotypes which were present at lower frequencies still appeared cross reactive to both EBV and CMV, with between 5% and 50% responsive cells, which was higher than the percentage of responsive cells in the control (see clonotypes, 6, 15, 16 and 29 in **Supplementary Table 1 and Supplementary Figure 2b**).

**Table 1.** Frequency of donor TA-specific T-cells as measured in IFN-γ ELISpot assay. 200,000 cells were tested per well. SFC = spot forming cells

|  | IFNγ response to stimulating antigens (IFN-γ SFC) |  |  |  |  |
|  | MAGEA4<sup>230-239</sup><br>(GVYDGREHTV) | MAGEB2<sup>231-240</sup><br>(GVYDGEEHSV) | KRAS G12C<br>(VVVGACGVGK) | ESR1 Y537S | ESR1-D538G |
|---|---|---|---|---|---|
| Donor 1 | 174 | 111 | Not Tested | Not Tested | Not Tested |
| Donor 2A | 0 | 1 | 462 | Not Tested | Not Tested |
| Donor 2B | Not Tested | Not Tested | Not Tested | 1587 | 1633 |

To further investigate the “cross-reactive” CD8+ clonotypes, we integrated the data from all samples and highly variable genes were selected prior to performing scaling, principal component analysis (PCA), clustering and UMAP projection [18]. The resulting UMAP was used to see if we could distinguish background from specific IFN-γ responses in single cells and analyze transcript expression across the stimulations (**Figure 1h-i methods, Supplementary Figure 2 and Supplementary Note 1**). Figures 1h-i show cells from high frequency reactive clonotypes (1,2,3,4,6,15,16 and 29). Each cell is colored by IFN-γ expression with marker labels on cells to define if the cells are in clonotypes that were classified as CMV specific (circles) or reactive to both CMV and EBV (triangles) (**Supplementary Figure 2a-b**). At least two cells from clonotypes 1-4 that were classified as CMV specific using the percentage of responsive cells in a clonotype, also expressed high levels of IFN-γ after EBV pepmix stimulation. This observation would result in false classification of EBV TCR specificity if using only single cell expression to identify EBV specific TCRs, highlighting the problem of using IFN-γ expression in single cells to identify antigen specific TCRs. Other cells in EBV-stimulated samples that appeared cross-reactive had high IFN-γ expression only at 3 hours post stimulation but not at 6-hours (**Figure 1h-i**, top and bottom panel right plot). Moreover, cells with high IFN-γ expression did not localize in one region of the UMAP and were distributed throughout the embedding.

To determine if the cells classified as responsive using IFN-γ could collectively elucidate a gene signature of TCR activation, we first performed differential gene expression analysis between IFN-γ high “responsive” and IFN-γ low “unresponsive” cells within the stimulated samples. High expression of IFN-γ was associated with general T-cell activation pathways including positive regulation of cytokines, inflammatory response and cellular response to cytokine stimulus (**Supplementary Figure 3**). There was no transcriptional signature that could differentiate between TCR activation and cytokine signaling available from the Enrichr GO Molecular Function libraries because the top three pathways were positive regulation of cytokine production, inflammatory response and cellular response to cytokine stimulus, reflecting the difficulty of distinguishing between TCR activation and cytokine signaling [19]. In summary, using single-cell IFN-γ transcription to determine TCR specificity is highly unreliable. It frequently yields false positives and works for only a small fraction of the TCR repertoire. This limitation occurs for two main reasons: first, pre-existing cytokine release immediately following TCR stimulation triggers cytokine signaling in nearby cells regardless of their actual specificity; secondly, not all cells within a single clonotype react to stimulation by upregulating IFN-γ mRNA.

### 2. Prediction of TCR specificity using dimension reduction is hindered by global transcriptional signatures

We next asked whether our dimension reduction (Figure 1h-i) with a k-nearest neighbors clustering algorithm, could deconvolute TCR-induced signaling from cytokine-induced signaling and other extrinsic sources of transcriptional variation that could contribute to the heterogeneous IFN-γ response in single cells. Cluster analysis identified a subset of cells (cluster 6 in **Figure 2a**) that was enriched in the stimulated samples (**Supplementary Figure 4a)**. However, 3 hours after stimulation cluster 6 contained only 1.62% and 9.83% of EBV- and CMV-stimulated cells respectively, while also containing 0.87% of cells from the unstimulated control (**Supplementary Figure 4b**). Consequently, cluster membership lacked the sensitivity and specificity required to predict TCR activation (**Figure 2b**). This poor performance was likely due to dominant global transcriptional programs including CD4+, CD8+ lineage and cell cycle associated gene expression, masking the more subtle transcriptional signature of TCR activation (**Figure 2 a and c**). To reduce this effect, we performed generalized linear regression, using the S and G2M cell cycle phases as covariates and followed this by clustering the corrected data (**Figure 2d-e, Supplementary Figure 5a-b, Supplementary Note 1**). Although this increased the number of clonotypes assigned a unique specificity (**Figure 2f**), membership of the activation cluster remained strongly biased towards large clonotypes, leaving most small clonotypes unclassified. TCR activation itself is known to promote cell-cycle entry [20–21], such that cell-cycle-associated transcription remains intrinsically linked to the activation state rather than representing an independent confounding variable. This phenomenon raises broader concerns about the suitability of conventional dimension reduction in T cell classification problems when the biological process of interest is coupled to dominant global transcriptional programs like cell-cycle progression.

**Figure 2:**
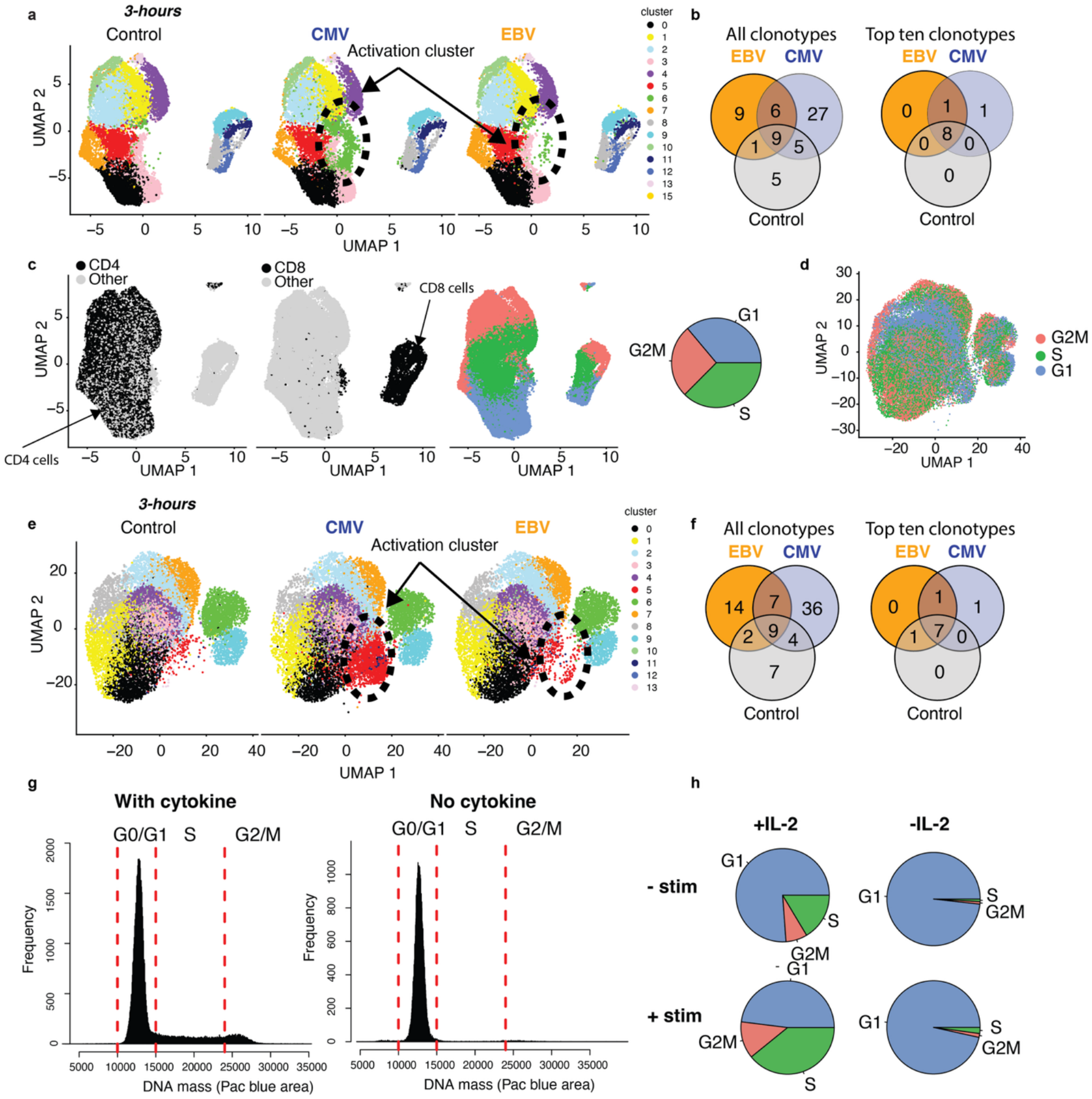
Clustering of TCR activated cells could not be used to identify clonotype specificity. a) Clusters from a shared nearest neighbor graph of control, CMV and EBV pepmix stimulated MVSTs (left to right respectively) represented with UMAP. Arrows indicate the activation cluster enriched only in the stimulated samples. b) Venn diagrams showing the number of unique clonotype CDR3*β* sequences from the cells in the activation cluster out of all cells (left) and the top ten clonotypes ranked by size (right) c) Same UMAP of MVSTs as in a) but with all samples combined and cells labelled as CD4, CD8 and by cell cycle phase (left to right respectively). d) UMAP of all MVSTs cells at 3-hours after stimulation and after cell cycle phases S and G2M have been regressed out. e) Clusters from a shared nearest neighbour graph of control, CMV and EBV pepmix stimulated MVSTs after cell cycle phases S and G2M have been regressed out (left to right respectively) represented with UMAP. Arrows indicate the activation cluster enriched only in the stimulated samples. f) Same Venn diagrams as shown in b) but for the UMAP shown in e). g) DNA mass of EBVSTs with and without IL-2 supplement. h) Pie chart showing the percentage of cells in each phase of the cell cycle determined by the DNA mass partitioned by the red bands shown in g). for EBVSTs with and without IL-2 supplement and with and without pepmix stimulation.

To test the possibility that the rapid release of cytokines following TCR stimulation influenced cell cycling within 3 hours, we generated EBV-specific T-cells (EBVSTs) and cultured them without cytokines until all were in G1. We then stimulated the EBVSTs with EBV pepmixes and IL-2 (**Methods**) and evaluated the cell cycle stage by flow cytometry. IL-2 alone pushed cells into S and G2/M phase, and this was enhanced by the addition of pepmixes, while pepmix alone induced only minor changes (**Figure 2g-h**). This explained the cycling of our MVST population that had been thawed and rested overnight in a low dose of IL-2 to maintain viability prior to pepmix stimulation. Indeed, labeling the MVSTs using cell cycle related genes predicted a balanced spread between the G0-G1, S and M phases of the cell cycle and an increase in the percentage of cells in S and G2M phase between 3 and 6 hours with or without stimulation, although scRNAseq predicted more cells to be in S and M phase than DNA mass (**Supplementary Figure 6**).

Our unsupervised dimension reduction to predict TCR specificity lacked sensitivity because unstimulated and stimulated MVSTs showed similar cell-cycle-biased clustering that could not be corrected with generalized linear regression. Hence, neither single cell IFN-γ expression nor unsupervised dimension reduction using k-nearest neighbor classification could accurately predict TCR activation and prospective application of classification methods may require cell-cycle matching.

### 3. Predictions of TCR specificity using differential expression lack sensitivity and specificity

To adjust for problems introduced by clonotype size bias and high expression of IFN-γ in bystander cells, we evaluated the zero inflated negative binomial (ZINB) statistical model that is designed to account for genes with an excess of zero counts, as expected in unstimulated compared with stimulated clonotypes, while simultaneously modeling the distribution of non-zero expression values [22]. When applied to the bulk population, the ZINB model clearly distinguished stimulated from unstimulated MVSTs in agreement with the IFN-γ transcript-based approach (**Figures 3a** and b). When applied to identical clonotypes in stimulated and unstimulated MVSTs the model detected stimulation-induced increases in both the proportion of cells producing IFN-γ transcripts and the transcript abundance after stimulation (**Figure 3c-d, Supplementary Table 2**). Clonotypes expressing TCRs 1-5 and 7-14 showed significant increases in IFN-γ following CMV stimulation and were predicted to be CMV specific. However, TCRs 6, 15 and 16 appeared cross reactive, although the associated p-values for clonotypes 15 and 16 were substantially stronger following EBV stimulation (p = 1.1x10^-7^ versus 2.7x10^-3^ and p = 2.4x10^-7^ versus 8x10^-3^ 2.s.f) (**Supplementary Table 2**).

**Figure 3:**
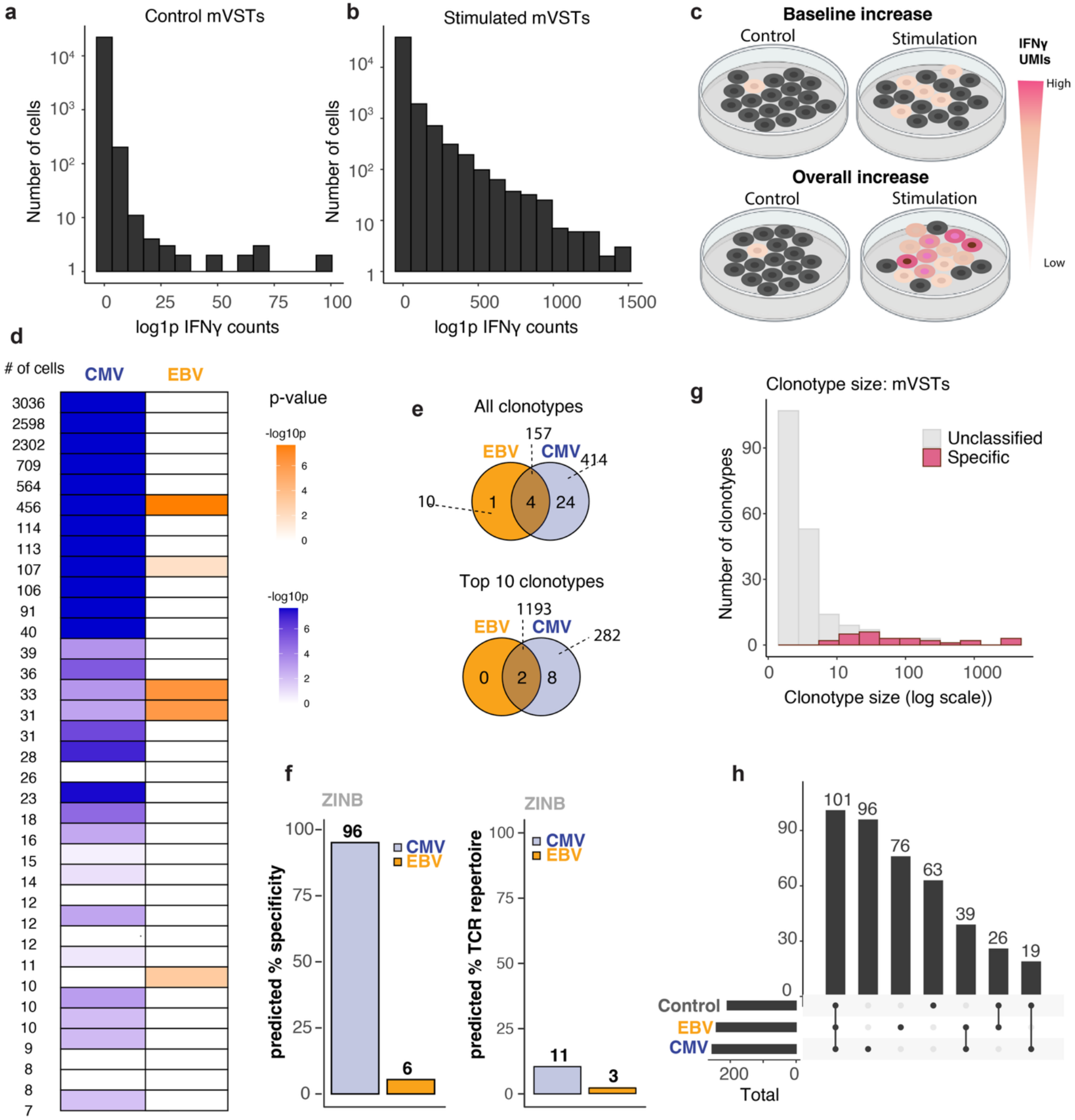
TCR activated cells in high frequency clonotypes can be identified by differential expression. a) Log-log scale plot of the number of cells binned by log1p IFN-γ UMIs detected in control MVSTs. b) Log-log scale plot of the number of cells binned by log1p IFN-γ UMIs in the stimulated MVSTs at the 3-hour time point after stimulation. c) Illustration showing the comparison between IFN-γ UMIs detected per clonotype between the control and stimulated samples. d) Top 35 clonotypes in the MVSTs sequenced 3-hours after stimulation and their specificity predicted by the ZINB model. Blue represents unique clonotypes predicted to have CMV specificity and orange represents clonotypes predicted to have EBV specificity. Color intensity matches the level of significance. e) Venn diagram showing the sharing of the predicted CMV and EBV specific clonotypes for all cells (top) and the top ten clonotypes only (bottom). f) Percentage of cells and TCRs (left and right respectively) predicted to be specific in each sample sequenced at 3-hours after stimulation. g) Number of clonotypes detected in control MVSTs plotted against their size. Color shows if the clonotype was predicted to be specific for either CMV or EBV viral peptides with the ZINB model. h) Number of unique clonotypes detected in the control and stimulated samples at 3-hours after stimulation.

Altogether, at 3 hours after stimulation, the model predicted 29 antigen-specific clonotypes, 4 of which appeared cross reactive (**Figure 3e**). Summing the cells belonging to clonotypes that were predicted to be specific produced bulk estimates of antigen-specific cells that closely matched those obtained using the proportion of IFN-γ-positive cells, predicting that 96% of cells expressed a TCR that was predicted to be CMV specific in the CMV stimulated sample and 6% of cells expressed a TCR that was predicted to be EBV specific in the EBV-stimulated samples (**Figure 3f, Supplementary Note 2**). Despite this concordance, the ZINB model classified only 29 of 504 clonotypes. The remaining 475 were too small to be classified with statistical significance and were left unclassified (**Figure 3g**). These clonotypes were at frequencies as small as 1 cell, precluding reliable assignment of antigen responsiveness because of sampling variability. Consequently, all clonotypes identified as responsive belonged to the 101 medium- or high-frequency clonotypes shared between the 3-hour samples (**Figure 3h**). Thus, although the ZINB model improved the statistical analysis of differential expression, it remained fundamentally limited by clonotype size and could not assign specificity to the large majority of low frequency TCRs. We therefore reasoned that, rather than relying on statistical comparisons across clonotypes, a transcriptional signature of early TCR activation might permit identification of antigen-responsive cells even within very small clonotypes.

### 4. A single-cell TCR activation signature (TAS) identifies antigen-specific clonotypes independent of clonotype size

Because differential gene expression, dimension-reduction and ZINB approaches all require multiple responding cells within a clonotype, they are inherently insensitive for the many antigen-specific clonotypes represented by only one or a few cells. We reasoned that early TCR activation might instead be recognized as a transcriptional state in individual cells, allowing antigen-responsive clonotypes to be identified independently of clonotype size. To test this hypothesis, we developed a TCR activation response score (TAS), based on the widely used Mahalanobis distance [23], that quantifies the similarity of each cell to a reference transcriptional program of TCR activation.

To define this reference program, we first identified genes that were consistently associated with activated cells across the independent analytical approaches described above. Candidate genes were selected because they were enriched both in ZINB-responsive clonotypes and in the activation cluster identified by dimension reduction (**Figures 2a; Supplementary Figures 8a– e**). We then used five canonical markers of TCR activation (IFN-γ, TNF-α, CD69, 4-1BB and CRTAM) as anchor genes to identify genes that were consistently co-expressed in both CD4+ and CD8+ T cells at 3 and 6 hours after stimulation. The intersection of these analyses generated a 25-gene signature comprising cytokines, chemokines, transcription factors, apoptosis-associated genes, NFKBID and other genes associated with early TCR activation (**Figure 4a; Supplementary Table 3**).

**Figure 4.**
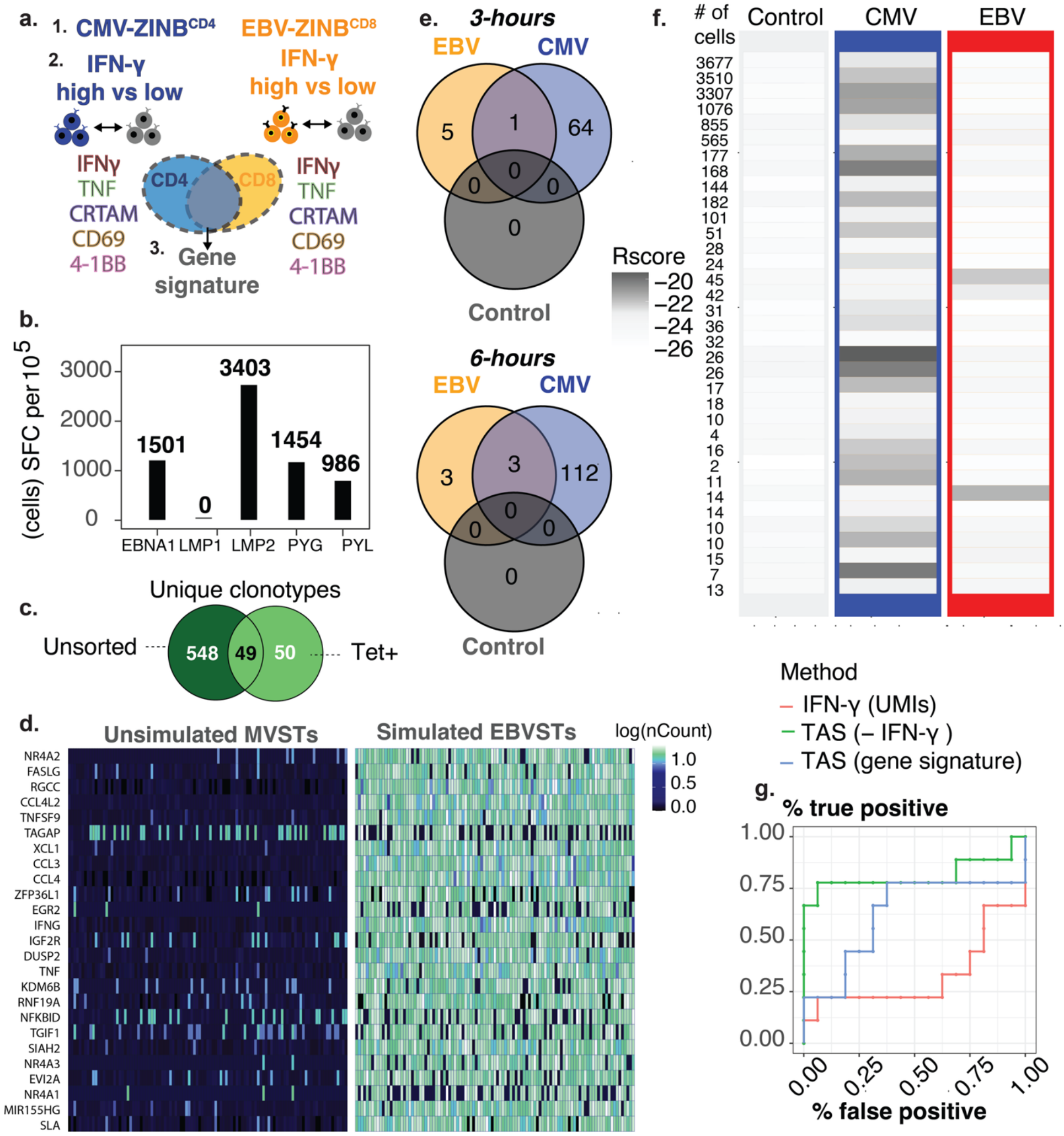
Single cell pathway analysis scores all clonotypes and predicts CMV or EBV TCR specificity. a) Illustration showing the hierarchical approach to differential gene expression analysis to identify a TCR activation gene signature of 25 genes. b) ELISpot showing the specificity of the activation reference dataset. c) Number of unique clonotypes used to produce an activation reference dataset. d) Heatmap showing the difference in expression of our 25 genes between the activation reference and unstimulated control. e) Venn diagram showing the predicted specificity of TCRs at the 3- and 6-hour time point using the TAS and gene signature with the EBVST reference dataset. f) Heatmap showing the TAS for the top 35 clonotypes ranked by size, for the control, CMV and EBV stimulation. No clonotypes were falsely classified as specific in the control sample. g) Relationship between true positive recall and false positive recall for different thresholds set by the TAS and IFN-γ UMI counts.

To determine if this signature represented bona fide antigen-specific TCR activation rather than nonspecific cytokine-mediated activation. An EBVST line was generated from the MVST donor and HLA-A24:02-restricted T cells recognizing the LMP2-derived PYL and TYG epitopes were isolated using peptide-MHC tetramers (**Figure 4b**) and TCR sequenced for identification. Bulk EBVSTs were then stimulated with the PYL and TYG peptides and analyzed by paired scRNA-seq and V(D)J sequencing to identify the corresponding antigen-specific clonotypes within the responding population (**Figure 4c**). Cells belonging to these 99 tetramer-defined clonotypes showed coordinated expression of the complete 25-gene signature, whereas unstimulated MVSTs expressed few or none of these genes (**Figure 4d**), confirming that the signature accurately represented early antigen-specific TCR activation.

The tetramer-defined antigen-specific cells were then used as an experimentally validated reference population from which a TAS was calculated for every cell in the MVST dataset (**Supplementary Note 3**). When applied to the antigen-stimulated MVST cultures, the TAS identified 151 antigen-specific clonotypes, substantially more than the 29 antigen-specific clonotypes identified by the ZINB model while maintaining agreement in predicted viral specificity across the 3- and 6-hour stimulation time points and reducing apparent cross-reactivity (**Figures 4e, f; Supplementary Figure 8f**). Importantly, unlike the previous approaches, every cell could be assigned a response score regardless of clonotype size.

To benchmark the TAS against existing approaches in the MVSTs, we used the independently identified PYL/TYG-specific clonotypes as a set of true-positive antigen-specific TCRs (TCRs 5, 29, 38, 43, 45, 98, 99 and 433 in **Supplementary Figures 9-10**). Clonotypes showing strong IFN-γ responses, based on the percentage of responsive cells in a clonotype, following CMV stimulation were used as false-positive EBV predictions (TCRs 1-4, 7-14, 17-18 and 20-21 in **Supplementary Figures 11–14 and supplementary Table 1** for the percentage of responsive cells in each clonotype). Compared with mean IFN-γ expression, dimension reduction and single-cell variational inference (scVI) [24], the TAS achieved the highest recall of true-positive clonotypes while maintaining the lowest false-positive rate, demonstrating superior discrimination of antigen-specific TCR activation.

Unexpectedly, removing IFN-γ from the activation signature further improved classifier performance (**Figure 4g**). Although IFN-γ is a canonical marker of T-cell activation, excluding it increased the number of LMP2-specific clonotypes identified before the first false positive from two to six of the 9 PYL/TYG-specific clonotypes in the MVSTs. The five-gene signature (RGCC, CCL4L2, TAGAP, FASLG and DUSP2) therefore discriminated antigen-specific from bystander activation more effectively than the original signature, suggesting that IFN-γ contributes disproportionately to cytokine-mediated bystander activation. However, removal of IFN-γ also increased false-positive predictions in unstimulated control cells (**Supplementary Figure 15**), indicating that combining the full 25 gene activation signature with an optimized IFN-γ independent signature may provide the best balance between sensitivity and specificity.

Overall, the TAS substantially outperformed differential expression, ZINB and dimension reduction by combining high specificity with markedly improved sensitivity. Unlike previous approaches, which depended on statistical comparisons across clonotypes, the TAS classified individual cells according to their transcriptional activation state, allowing antigen specificity to be assigned even to clonotypes represented by a single cell. Using this approach, 151 clonotypes (approximately 30% of all clonotypes), including 73 single-cell clonotypes, were assigned viral specificity without detecting reactive clonotypes in the unstimulated controls (**Table 2**). This result suggests that the TAS surpasses specificity of the other models. It predicted 30% of all clonotypes to be antigen-specific with no false positives detected in the control, compared with 6%, 7% and 23% for models based on the percentage of responsive cells, differential expression and dimension reduction, respectively. Although using IFN-γ expression in single cells identified a larger proportion of clonotypes (42%) to be specific, all of the top ten clonotypes were also predicted to be specific in the unstimulated control, indicating low specificity. Within the limits of the available data, the TAS also showed higher sensitivity than the other models, identifying more true-positive antigen-specific TCRs than the other models tested. To understand if the improvements in sensitivity and specificity of the TAS were due to an increase in the variance of the TAS within clonotypes or increased overall score in TCR activated cells, the percentage of cells above the threshold was recorded for the 3 hour stimulated samples (**Supplementary Table 4**).

**Table 2.** Table summarizing the utility of each computational method tested. Using specificity defined as the number of true negatives divided by the number of true negatives plus false positives and sensitivity as the number of true positives divided by the number of true positives plus the number of false negatives per sample, each model can be grouped by specificity and sensitivity. Using the number of clonotypes classified as specific in the control as an estimate of the number of false positives, the number of clonotypes classified as not specific in the control as an estimate of true negatives and the number of clonotypes with known specificity that were correctly classified, the number of true or false positives and negatives could be approximated. Although IFN-γ alone classified the most clonotypes as specific, many of these were also classified as specific in the control, demonstrating the lack of predictive power of IFN-γ alone. Out of the remaining models, our experiments indicated that the TAS produced the best overall prediction of TCR specificity.

| **Problem** | **Method** |  |  |  |  |  |
|  | **IFN-γ alone** | **% reactive cells** | **ZINB model** | **Dimension reduction** | **TAS** | **Ideal** |
|---|---|---|---|---|---|---|
| Specificity | Low | Medium | Low | Medium | Medium | High |
| Sensitivity | Medium | Low | Low | Medium | Medium | High |
| False negatives | High | High | High | Low | Low | None |
| False positives | High | Low | Medium | High | None | None |
| % classified clonotypes | 42% | 6% | 7% | 23% | 30% | 100% |
| True positives only in large clonotypes | No | Yes | Yes | No | No | No |

### 5. The TAS prioritizes antigen-specific TCRs with high functional avidity

A second challenge in TCR discovery is not just identifying antigen-specific TCRs but prioritizing those with the greatest functional activity. To determine whether the TAS could rank TCRs according to functional responsiveness, we took advantage of three previously generated non-viral tumor antigen-specific T-cell lines in which candidate TCRs had been selected using ranked IFN-γ UMI counts from scRNA-seq and subsequently cloned and functionally validated after expression in primary T cells [25]. The T-cell lines were generated from two healthy donors following repeated stimulation with autologous dendritic cells pulsed with the cancer-testis antigens MAGEA4 and MAGEB2 for donor 1 or the hotspot neoantigens KRAS G12C and ESR1 Y537S/D538G for donor 2 and expanded using a potent cytokine cocktail (IL-2, IL-6, IL-7, IL-12 and IL-15) (**Figure 5a, Methods**) [26]. Although this culture system expands tumor antigen-reactive T cells, it also promotes substantial cytokine-mediated bystander proliferation, making identification of truly antigen-specific TCRs challenging. Consistent with this, IFN-γ ELISpot assays showed that only a minority of cells within each line recognized the stimulating antigen (**Table 1**; **Figures 5b, c**).

**Figure 5.**
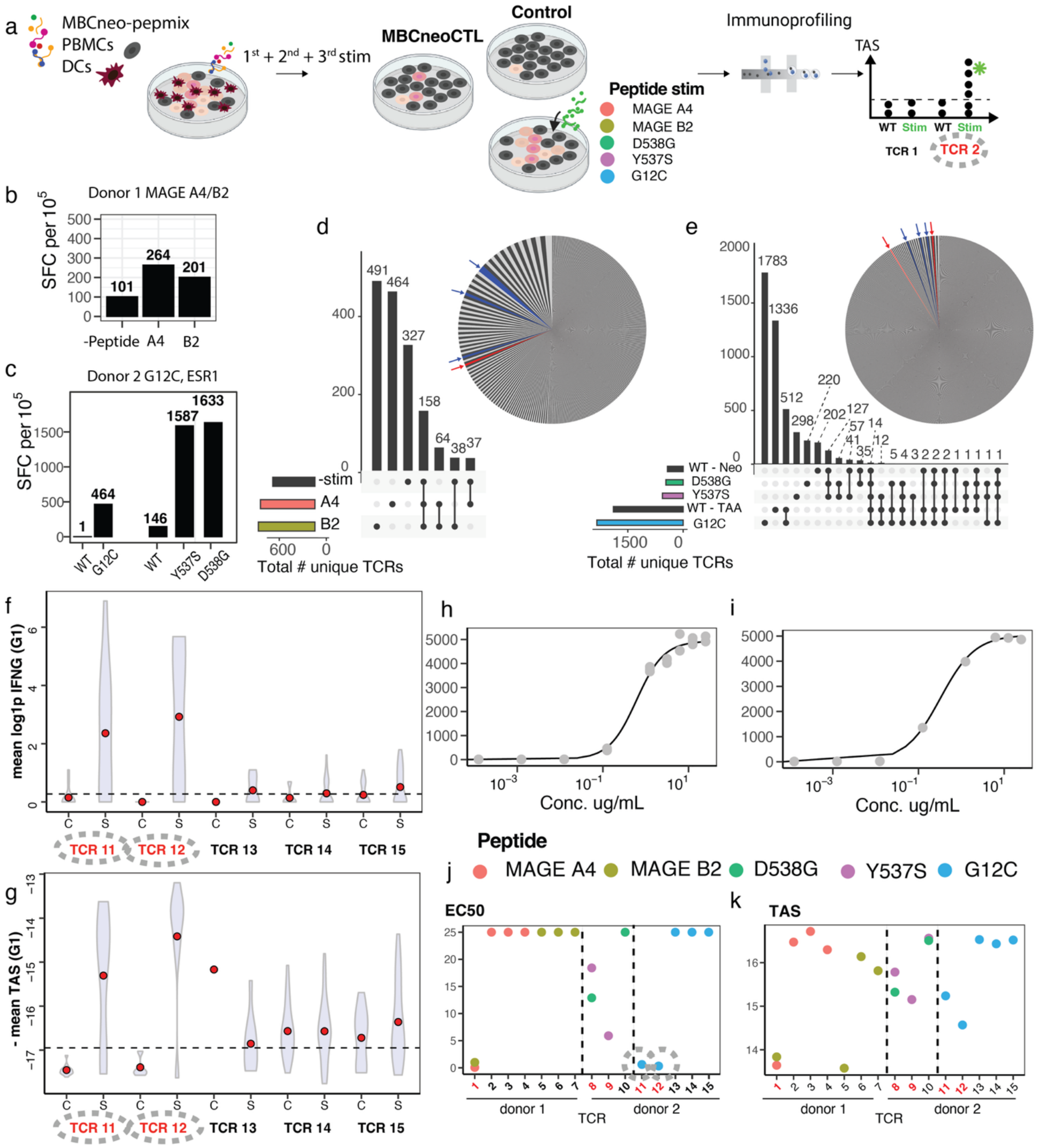
TCRs with optimal characteristics can be ranked by their TAS. a) Illustration of the MBCneo-CTL manufacture process, sequencing and use of the TAS to select and functionally test transgenic TCR functional avidity. b-c) ELISpot counts for the wild type peptides and the neo- and tumor associated antigen peptides that were used to identify TCRs. d-e) Pie charts showing the proportion of cells in each clonotype. Colors indicate which TCRs were functionally tested, red representing antigen specific clonotypes and blue indicating false positives after selection using INF-*γ* and upset plots showing the number of unique clonotypes and their sharing across scRNAseq samples for donor 1 & 2. f) Violin plots showing mean log1p counts of IFN-γ of four TCRs tested for specificity to the KRAS G12C target peptide, for the control (C) and stimulated samples (S). Dashed line shows the cutoff used for prediction of specificity of TCRs 11-15 using mean IFN-γ counts. g) Violin plots showing the mean TAS of the same TCRs and samples plotted above. h) Functional avidity of activated T cells transduced with TCR 11. Grey dots show replicates of the ELISpot assay for different concentrations of peptide and black dots show the logistic function fit. i) Same as h), but for TCR 12. j) EC50 for all TCRs tested. k) TAS for all TCRs tested.

Analysis of the original scRNA-seq datasets showed that all three cultures were dominated by single-cell clonotypes, particularly for the donor 2 G12C line (**Figures 5d, e**), a situation that our previous analyses predicted would limit both ZINB- and IFN-γ-based identification of antigen-specific clonotypes.

In the KRAS G12C-specific line, five candidate TCRs (#11-15) had originally been selected for cloning based on elevated IFN-γ UMI expression following peptide stimulation (**Figure 5f**). However, functional testing after cloning demonstrated that only TCRs #11 and #12 specifically recognized KRAS G12C in peptide titration ELISpot assays (**Figures 5h, i**). When the original scRNA-seq data were reanalyzed using the TAS, only these two TCRs were predicted to be antigen specific (**Figure 5g**). Moreover, the TAS correctly ranked TCR #12 above TCR #11, consistent with its higher functional avidity measured experimentally.

Similar findings were obtained for the MAGEA4/MAGEB2-specific line. Seven candidate TCRs had originally been selected using IFN-γ UMI expression, but only one retained antigen specificity following cloning and functional testing with TCR #1 responsive to and cross-reactive with epitopes in both MAGEA4 and MAGEB2. Again, the TAS correctly identified the functional TCR. Likewise, three candidate TCRs (#8-10) had been selected from the ESR1-specific line, of which only two proved antigen specific after cloning and expression. These were again correctly identified by the TAS.

Across all 17 cloned TCRs, the TAS correlated with functional avidity determined by peptide titration (EC50) (ρ = 0.72, 2 d.p, P < 0.005; **Figure 5j, k**) [25, 27]. These findings suggest that the TAS may not only improve identification of rare antigen-specific TCRs but also prioritize those with superior functional characteristics. Although this validation cohort was relatively small, it demonstrates the potential of transcriptional response scoring to address a second major challenge in TCR discovery: selecting the most therapeutically valuable TCRs for downstream development.

## Discussion

We developed a transcriptional approach to identify individual, antigen-specific TCR clonotypes with functional properties that separated them from the generalized activation state of bulk populations. Using MVSTs as a model of polyclonal antigen-specific responses, we derived a TCR activation signature and used it to calculate a TCR activation score (TAS) for each cell. Unlike approaches that depend on differential expression across multiple cells within a clonotype, the TAS could identify responsive clonotypes represented by only one or a few cells. The method increased detection of known antigen-specific TCRs while reducing false-positive assignments and was subsequently validated in T-cell lines containing rare tumor antigen-specific clonotypes.

A central finding was that IFN-γ expression alone was a poor discriminator of antigen-specific TCR activation, particularly among rare clonotypes. This likely reflects both heterogeneity in IFN-γ expression within the cells of a clonotype and overlap between TCR- and cytokine-induced transcriptional programs. IFN-γ expression varies with the strength of TCR–peptide interaction [28], while cytokines released rapidly during stimulation can activate neighboring cells independently of their TCR specificity. For example, T cells contain pre-existing cytokines such as TNF-α that can be released within seconds of activation as well as pre-existing IFN-γ and TNF-α transcripts that permit TNF-α production within 30 minutes of TCR stimulation [29–31]. Secreted TNF-α can activate NF-κB in neighboring cells independently of TCR engagement, while inflammatory cytokine combinations that include TNF-α can induce TCR-independent IFN-γ production by memory CD8 T cells [32]. Such bystander signaling may explain why removal of IFN-γ from the TAS improved discrimination of cognate TCR activation. Conversely, antigen-specific cells receiving weaker TCR signals may express little IFN-γ. These effects can produce both false-positive and false-negative assignments when IFN-γ expression alone is used to infer TCR specificity.

The TAS addresses this problem by integrating information from multiple genes associated with early TCR activation rather than relying on a single canonical marker. Starting with genes identified independently by differential-expression and dimension-reduction approaches, we defined a 25-gene signature that was coordinately expressed by experimentally validated antigen-specific T cells following cognate peptide stimulation. The improved discrimination between cognate TCR activation and bystander responses resulting from IFN-γ removal further demonstrates that the most abundant or familiar activation marker is not necessarily the most informative marker of antigen-specific signaling. Indeed, the optimized five-gene signature suggests that a relatively small transcriptional program can capture sufficient information to identify early TCR activation in individual cells.

Similar limitations apply to individual activation-induced surface markers. CD69 and 4-1BB can be induced by cytokine-mediated signals independently of cognate TCR engagement, whereas combinations of activation-induced markers can improve specificity [33–34]. The TAS extends this principle by integrating multiple components of the early transcriptional response to distinguish cognate TCR activation from overlapping bystander signals.

Existing computational approaches to TCR specificity also address this problem, but not without limitation. Methods based on the CDR3 sequence can predict specificity without transcriptional data, but their performance is generally greatest for antigen-HLA combinations well represented in training datasets [35–36]. Transcriptional approaches do not require prior knowledge of the relationship between TCR sequence, peptide and HLA and can therefore interrogate responses to less well-characterized antigens. Dimension-reduction methods such as PCA and UMAP can identify activation-associated populations but may obscure biologically important variation by introducing noise into the data, leading to technical artefacts [37–42], while neural networks, variational autoencoders and dynamic gene-network approaches can model more complex transcriptional relationships but may still have difficulty distinguishing TCR-mediated activation from overlapping bystander signaling [24,43–44].

An important advantage of the TAS is therefore its ability to interrogate the large fraction of the TCR repertoire represented by low-frequency clonotypes. These clonotypes cannot readily be evaluated by statistical methods that require multiple cells of the same clonotype, yet may include TCRs recognizing tumor antigens or other uncommon epitopes. Because the TAS identifies the transcriptional consequence of TCR engagement rather than inferring specificity from the TCR sequence, it does not require prior knowledge of antigen-specific TCR sequence motifs or HLA restriction. Antigen specificity is instead inferred by determining which stimulation induces the TCR activation state. This provides a potentially useful strategy for identifying rare TCRs against antigens for which few validated TCR sequences are available.

Several limitations remain. Validation against larger sets of independently defined antigen-specific and nonspecific TCRs will be required to establish the accuracy of the TAS across an entire repertoire. Such benchmark datasets are difficult to generate because repertoire sampling is incomplete: in samples of approximately 10,000 cells, many clonotypes are detected only once and may not be recovered in replicate samples [45–46]. Classification may also vary with scRNA-seq quality control, normalization and processing, for example the exact numbers provided in the results will change slightly under different processing methods applied to the sequencing data. Additional studies across antigens, HLA types, T-cell phenotypes and culture conditions will therefore be required to determine the generalizability of the current activation signature. Larger numbers of independently characterized TCRs will also be required to determine how accurately the TAS predicts functional avidity.

In summary, by identifying antigen-responsive TCRs from the multigene transcriptional state of a single cell, our method overcomes the critical limitations of current screening technologies. It captures rare antigen specific TCRs for future study that would be missed by “traditional” methods. It also removes the inaccuracies of relying on single specific markers like IFN-γ or the bottleneck of requiring prior knowledge of HLA restriction. By directly linking a TCR sequence to a functional response, this strategy could accelerate the discovery of rare, potent TCRs within complex patient samples for use in precision immunotherapies.

## Methods

### MVST generation

Healthy donor PBMCs, depleted of the CD45RA+ fraction to remove naïve T-cells and NK cells, were stimulated with peptide libraries (15mers overlapping by 11 amino acids from JPT Biotechnologies, Berlin, Germany) (pepmixes) spanning the entire protein sequences of CMV pp65 and IE1; EBV LMP1, LMP2, EBNA1, BZLF1 and BRLF1; adenovirus hexon and penton; and BKV Large T and VP1 in 45% Click’s Medium (Gibco,Waltham, Massachusetts ) 45% RPMI 1640 Hyclone (Logan Utah) , 10% FBS (Gibco) and 2mM Glutamine (Hyclone) in the presence of IL-7 and IL-15 (R&D Systems Minneapolis, Minnesota). On day 9 they were restimulated with an irradiated complex of autologous activated T-cells pulsed with the same viral pepmixes and an HLA-negative LCL (ULCL, Baylor College of Medicine) to provide further stimulation. The cells were cryopreserved on day 18. EBVSTs were similarly generated using only EBV pepmixes. Pepmixes cat # PM-EBV-LMP1; LMP2, cat # PM-EBV-LMP2; BZLF1, cat# PM-EBV-BZLF1; EBNA1, cat # PM-EBV-EBNA1; BRLF1, cat# PM-EBV-BRLF1)

### Cell cycle analysis by Flow cytometry

EBVSTs were cultured from fresh until they stopped cycling. Three days after culture, cells were restimulated with and without IL-2 and for each of these conditions, with and without EBV pepmixes and three hours later fixed and stained with Vybrant^TM^ DyeCycle^TM^ Violet Stain (Invitrogen, Ref V35003). Samples were analyzed using a BD FACS Canto II. Files in fcs format were loaded into R and analyzed as documented in the online code.

### Selecting an activation reference dataset and single cell RNA sequencing of EBVSTs and tetramer sorted EBVSTs

EBVSTs were generated from the HLA A24:02 MVST donor by stimulation of CD45RA-depleted PBMCs with the EBV pepmixes plus the known HLA A24:02 -restricted LMP2 peptides PYLFWLAAI (PYL) and TYGPVFMCL (TYG). Seven days after the second stimulation, EBVSTs were stained with the PYL and TYG HLA A24:02 MHC tetramers (Baylor College of Medicine) conjugated with phycoerythrin (PE) at a concentration of 1:200 in FACs buffer PBS + 2% calf serum + 0.1% sodium azide. Tetramer binding cells were then sorted using Sony Cell sorter then stimulated with the peptides PYL, PYG for 3 hours, before submitting for scRNA sequencing with VDJ repertoire sequencing at the Baylor College of Medicine Genomics Core. Cells were sequenced at read depths in accordance with 10X genomics recommended guidelines. Thirty-seven PYL and TYG specific clonotypes were confirmed by the TCR annotation of the tetramer sorted sample and these clonotypes were used to generate the activation reference dataset from within the parental EBVSTs.

### Single cell RNA sequencing of MVSTs

Thawed MVSTs were cultured overnight in low dose IL-2 (20 units per mL), stimulated with each viral pepmix cocktail then harvested at 3- and 6 hours for sequencing using the 10X genomics kit, unstimulated MVSTs provided controls.

16,000 single cell MVSTs responding to CMV, EBV and a control (non-stimulated) were prepared for each stimulation and loaded onto a chip and sequenced at the Baylor College of Medicine Genomics Core at read depths of 200 million reads per library (gene expression library) samples and 50 million reads per library (TCR V(D)J libraries). FASTQ files were processed with the software cell ranger multi, and count matrices were analyzed in the software activation of cells & sequencing for the classification of cells (aocseq), **Supplementary Note 1**.

### Single cell analyses and functional assays of T-cells specific for tumor associated antigens

TA and neoantigen specific T-cells were manufactured from the whole PBMCs of two healthy donors in the presence of peptide-pulsed dendritic cells and multiple cytokines, following the method as described in [25]. Donor 2 (ESR1 Y537S/D538G) T cells were stimulated with a library of overlapping 15-mer peptides spanning six driver missense mutations (4-5 peptides per mutation) in *AKT1*, *ESR1*, and *PIK3CA* [25]. Donor 1 (MAGEA4/B2) and Donor 2 (KRAS G12C) T cells were stimulated with select 9- to 11-mer peptides derived from tumor associated antigen and KRAS mutations identified in public immunopeptidomics datasets and predicted to bind common HLA alleles corresponding to each donor (14 and 17 peptides, respectively) [47–49]. Donor 1 (MAGEA4/B2) T cells used for scRNAseq were stimulated twice and expanded for approximately 16 days. Donor 2 (ESR1 Y537S/D538G) T cells used for scRNAseq were stimulated three times and expanded for approximately 24 days. For Donor 2 (KRAS G12C), scRNAseq was performed on 2x stimulated T cells (approximately 16 days expansion) and 3x stimulated T cells (approximately 24 days expansion) that were pooled together at a 1:1 ratio.

Prior to sequencing, expanded T cells were thawed and rested overnight in medium with IL-15 (1.25 ng/mL) and IL-2 (25 U/mL) and then stimulated with MAGEA4/B2, KRAS G12C, Y537S, or D538G peptides. These cells were labeled with the TotalSeq-C0255 to C0258 hashtag library and then pooled into samples of 20,000 cells for sequencing by a NovaSeq 6000 sequencer [read 1, 28 bp; index 1, 10 bp; index 2, 10 bp; read 2, 90 bp] at read depths of 400 million reads per library (gene expression library) and 100 million reads per library (TCR V(D)J and surface hashtag libraries). FASTQ files were processed with cell ranger multi and count matrices were analyzed in the software aocseq. TCR sequences were synthesized and cloned into an SFG retroviral expression plasmid following the methods described in [25]. Functional avidity assays were performed following the methods described in [25], whereby 1x10^5^ TCR Ts were cultured with 1x10^5^ PBMCs in the presence of multiple concentrations of KRAS^G12C^, ESR1^Y537S^, ESR1 ^D538G^, MAGEA4, or MAGEB2 peptides and corresponding WT sequences (when applicable) in an IFN-γ ELISpot assay. TCR Ts expressing the functional TCRs 1, 8, 9, 11, and 12 were generated from autologous T cells that were restimulated with autologous OKT3 blasts or DCs pulsed with cognate peptide 7-9 days prior to functional evaluation by ELISpot. TCR Ts expressing TCRs 2-7 and TCR 10 were generated from allogeneic and autologous T cells, respectively, and did not receive additional cognate peptide restimulation as they demonstrate no-peptide specificity upon initial ELISpot screening. The EC50 was calculated by fitting the data to the symmetric log-logistic model in R [27] such that

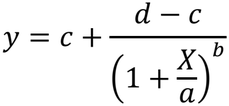

y is the response, c is the upper asymptote, d is the lower asymptote, X is the concentration of the peptide, a is the relative EC50/IC50 and b is the slope.

## Data and code availability statement

After removal of all human research participant identifiers, raw data for single-cell sequencing were deposited in the Gene Expression Omnibus under accession number GSE332906, which is publicly available. The methodology and TAS can be applied using the R package aocseq https://github.com/MaeWoods/aocseq. R scripts and source data are provided with this paper and can be used to reproduce the main and supplementary text. These can be downloaded from zenodo https://doi.org/10.5281/zenodo.20458162

## Acknowledgements, funding statement, author contributions, competing interest declaration, additional information

CMR has relationships with Marker Therapeutics, LLC. US (Equity) and Kalaris (equity). MKB has relationships with Marker Therapeutics, LLC. US (Equity Consulting/Scientific Advisory Board). Allogene (equity and SAB membership Coya (Equity, /Scientific Advisory Board), Memgen (SAB), March BIO (equity and SAB membership and Kalaris (Equity). PS, CR, MW, AM and VH have submitted a patent application for TCR discovery. MW holds shares in Oxford Biomedica (OXB). This work was supported by CPRIT RP240438 to CMR and 5 P50 CA126752 to MKB and CMR. PS was supported by the Center for Cell and Gene Therapy Research Training Program T32 HL092332

## Additional information

Corresponding author: C.M.R. Author contributions: M.W., V.H., M.K.B. and C.M.R. conceived and designed the research. M.W. and N.C. performed the computational analysis. S.S., P.S., R.F., and A.M. performed the laboratory experiments. C.M.R., and M.W. wrote the manuscript. All authors reviewed and approved the final version of the manuscript.

## Extended data

**Supplementary Table 1:**

Excel spreadsheet containing the TCR sequences of all clonotypes detected in the control MVSTs and the MVSTs stimulated with EBV and CMV pepmix at the 3 and 6 hour time point. Spreadsheet contains the average size of each clonotype and the percentage of responsive cells per clonotype.

**Supplementary Table 2:**

Excel spreadsheet containing the p-values of the ZINB model for each TCR in the control and 3 hour stimulated samples.

**Supplementary Table 3:**

The 25 gene signature used to create the TAS reference matrix.

**Supplementary Table 4:**

Excel spreadsheet containing the TCR sequences of all clonotypes detected in the control MVSTs and the MVSTs stimulated with EBV and CMV pepmix at the 3 hour time point. Spreadsheet contains the average size of each clonotype and the percentage of responsive cells per clonotype. Columns R, S & T contain the percentage of cells above the TAS threshold. Supplementary Information is available for this paper. PDF containing supplementary methods.

### Supplementary Figures

**Supplementary Figure 1.**
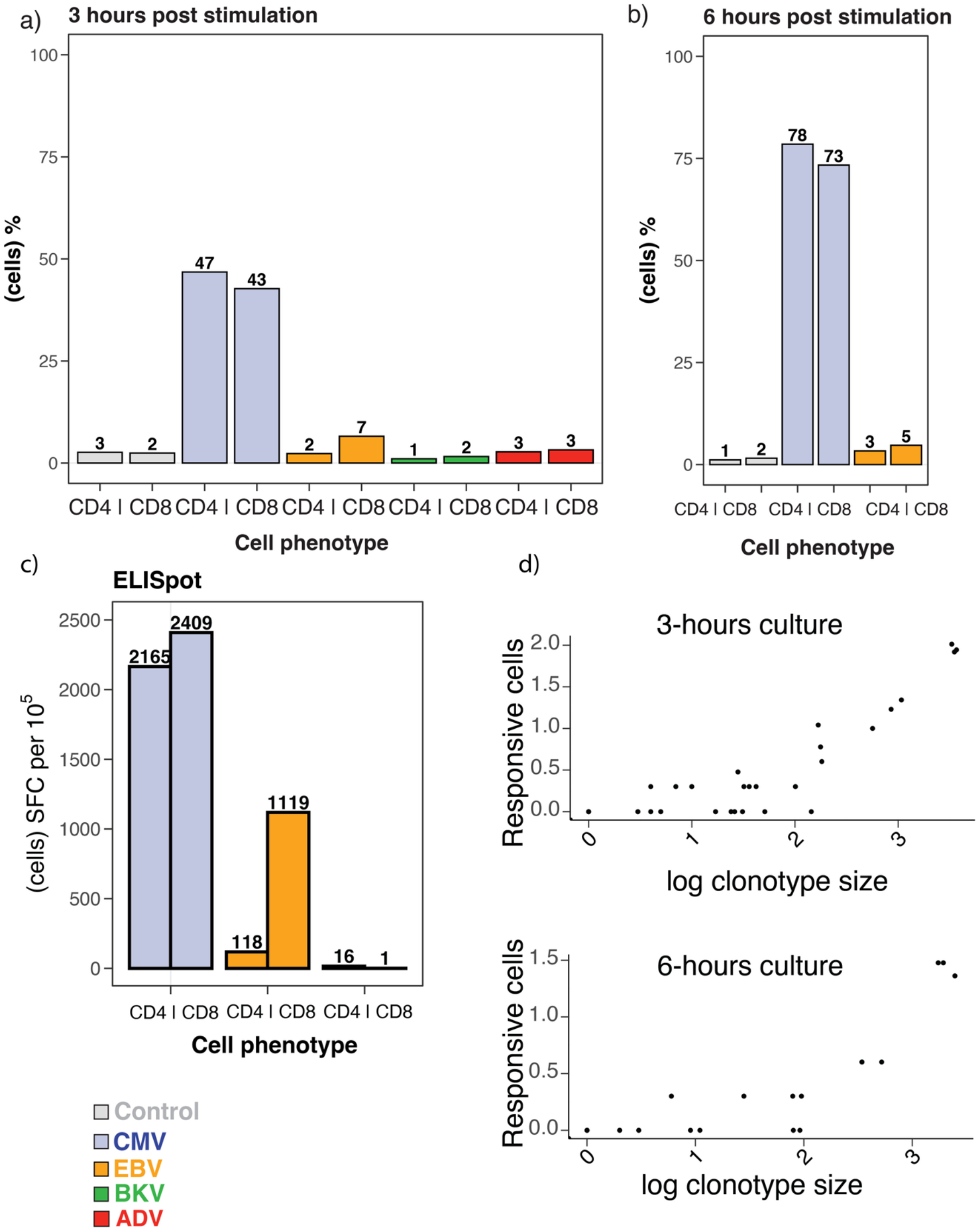
Percentage of cells in MVSTs with IFN-γ counts at or above that of the control residuals compared to ELISpot data. a) Percentage of cells with IFN-γ mRNA intensity at or above the control residual sequenced 3 hours after stimulation. Cells were labeled as CD4 and CD8 by their mRNA b) Same plot as the data shown in a) but for the scRNAseq control, CMV and EBV stimulated samples sequenced 6-hours after stimulation. c) ELISpot showing spot forming counts 18 hours after stimulation for the CD4 and CD8 subsets. d) Number of responsive MVSTs with IFN-γ counts at or above that of the control residuals within the control, plotted against log10 clonotype size.

**Supplementary Figure 2.**
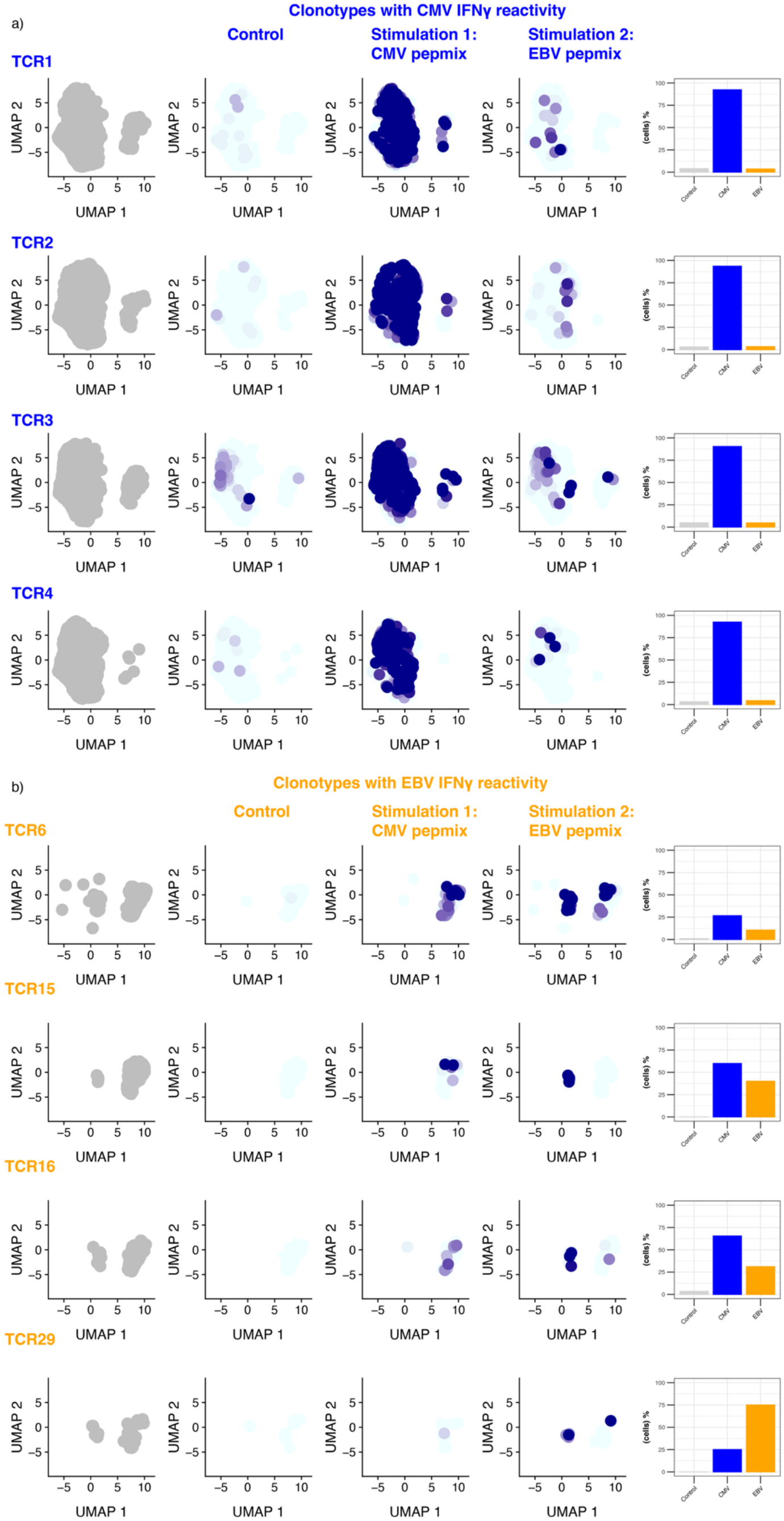
a) UMAP projection of all cells in each clonotype shown (TCRs 1-4, left column) and log1p IFN-γ mRNA UMIs for clonotypes selected by at least 10% of cells at or above the control residual sequenced 3 hours after CMV stimulation. b) UMAP projection of all cells in each clonotype shown (TCRs 6,15-16 and 29, left column) and log1p IFN-γ mRNA UMIs for clonotypes selected by at least 10% of cells at or above the control residual sequenced 3 hours after EBV stimulation.

**Supplementary Figure 3.**
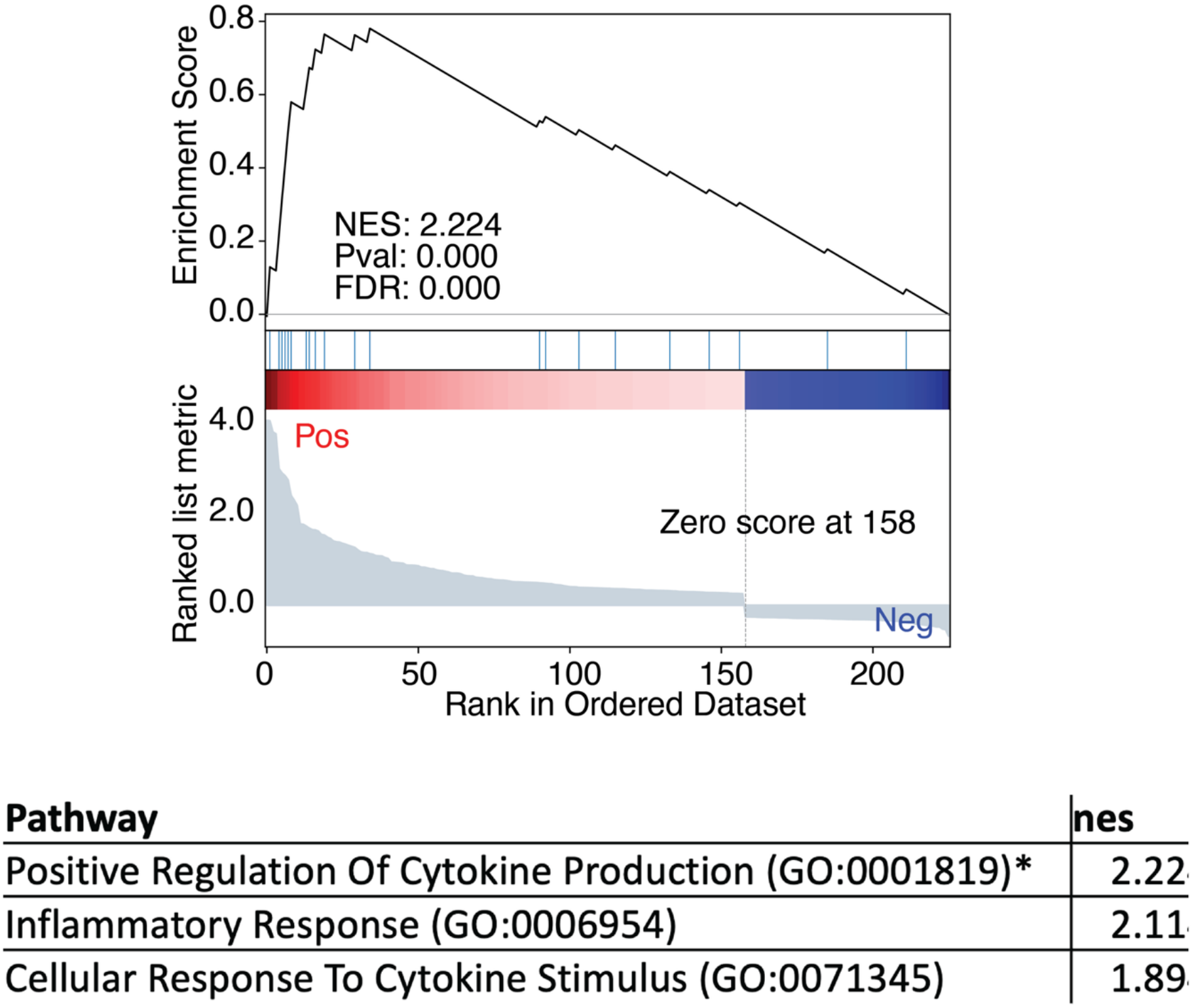
Transcriptional profile of cells in MVSTs with IFN-γ counts at or above that of the control residuals. GSEA of the positive regulation of cytokine production (GO:0001819) available from the enrichr GO Molecular Function 2021 library [14], showing differentially expressed genes between cells with high IFN-γ expression (responsive cells) and cells with low expression in the 3- and 6-hour integrated scRNAseq data.

**Supplementary Figure 4.**
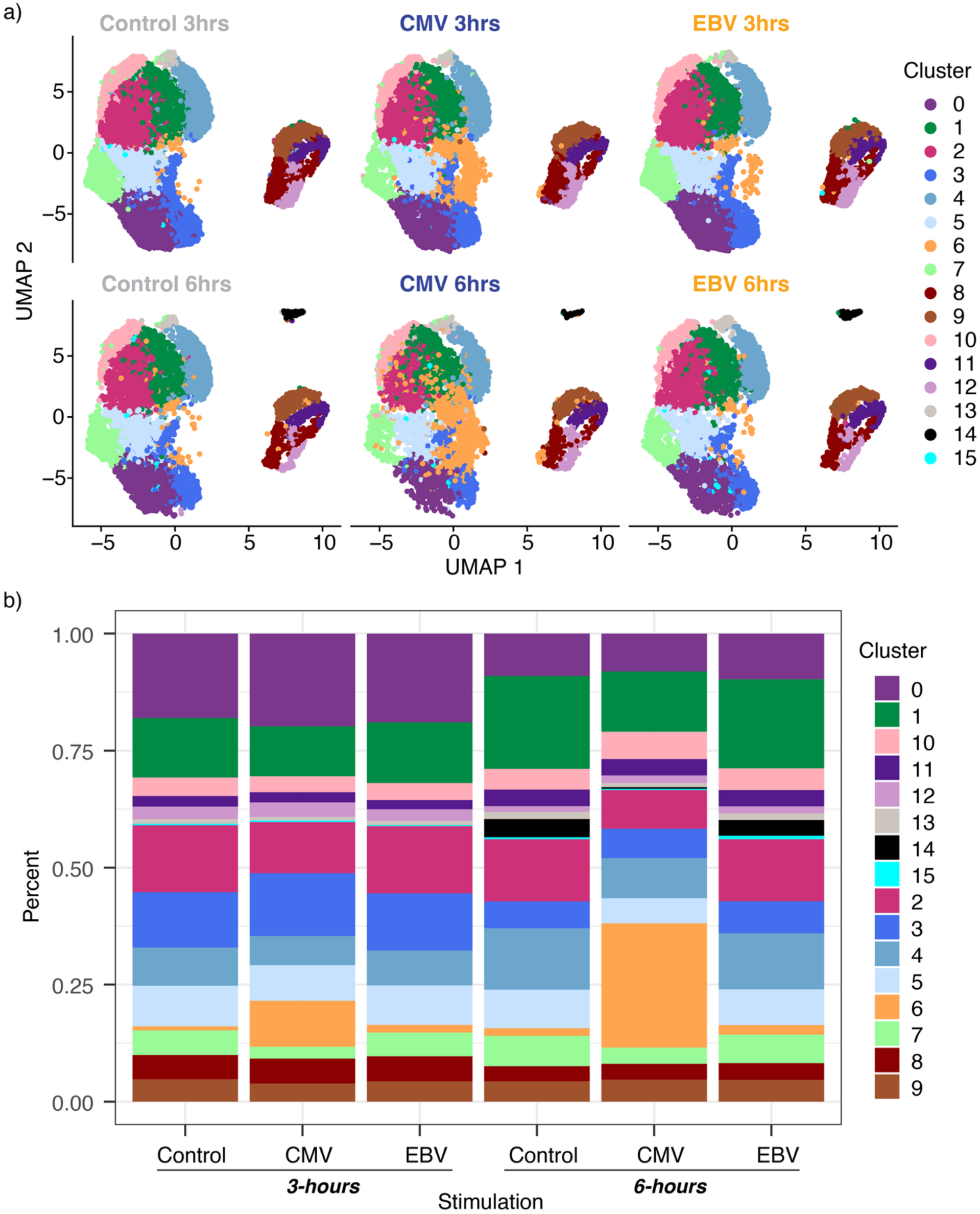
UMAP projection of cell clustering of integrated MVST scRNAseq data. a) UMAP of the integrated MVST data. b) Bar chart showing the percentage of cells assigned to each cluster for each individual stimulation.

**Supplementary Figure 5.**
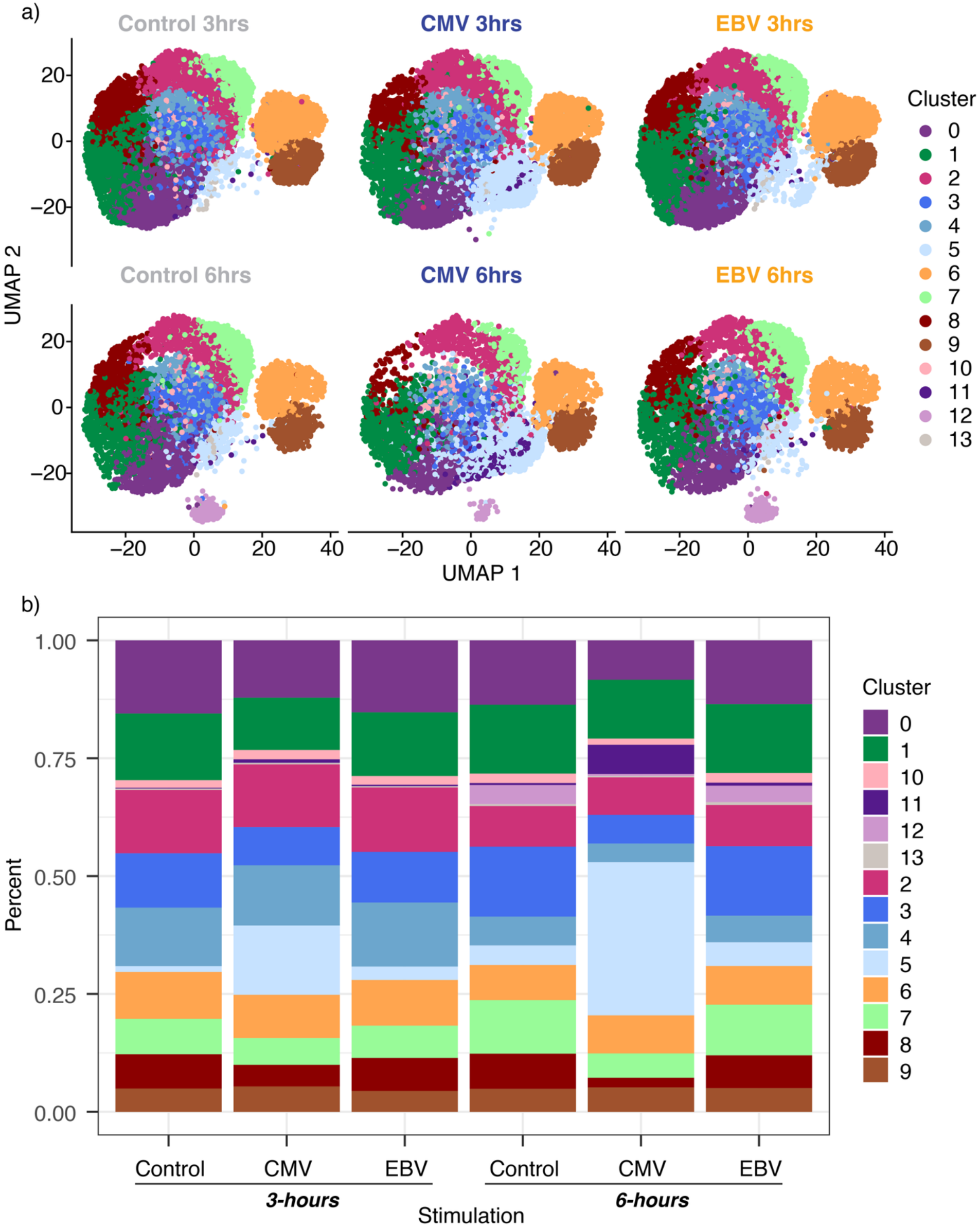
UMAP projection of cell clustering of integrated MVST scRNAseq data with cell cycle related genes regressed out. a) UMAP of the integrated MVST data. b) Bar chart showing the percentage of cells assigned to each cluster for each individual stimulation.

**Supplementary Figure 6.**
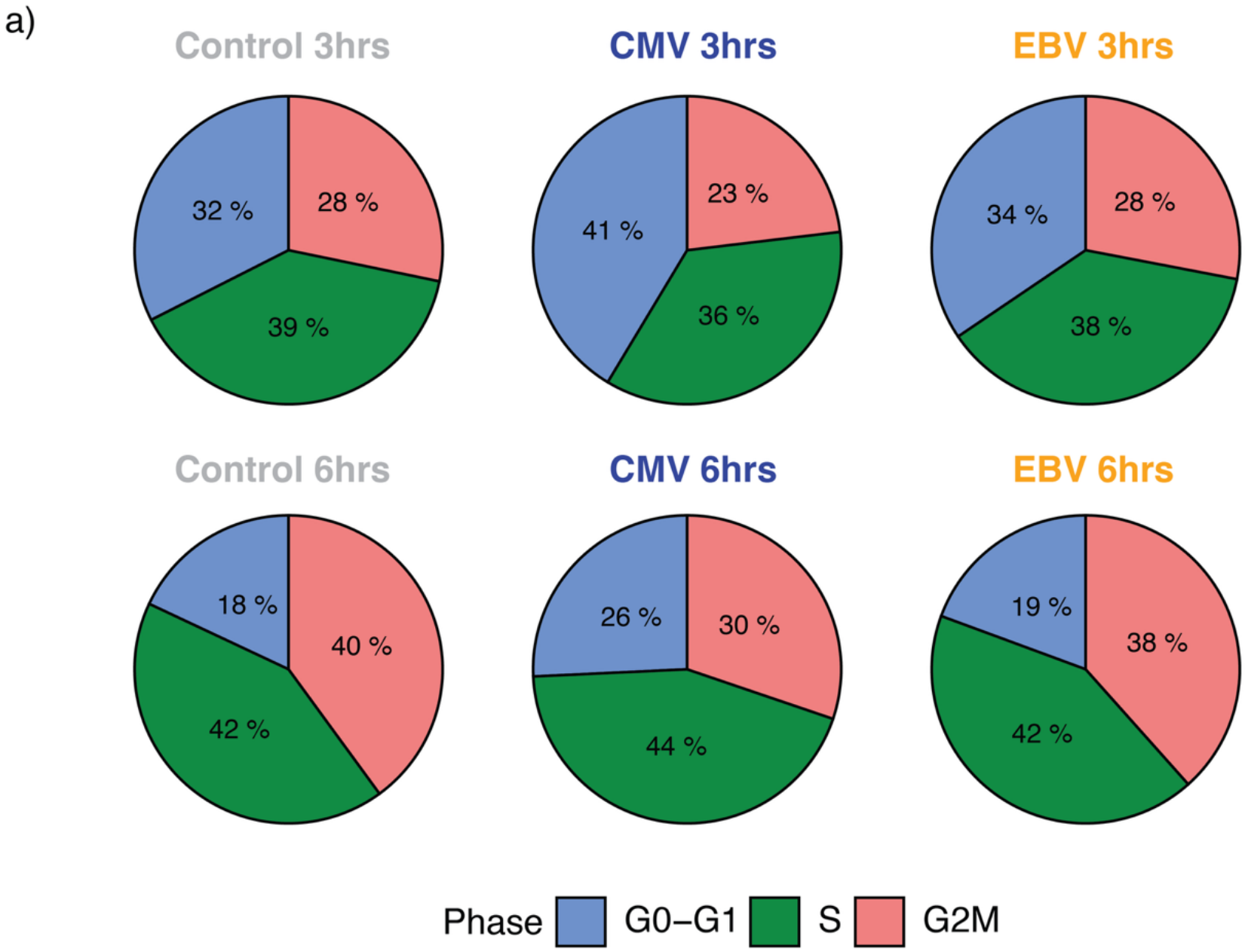
Percentage of MVSTs in each phase of the cell cycle. a) Percentage of control, CMV and EBV stimulated MVSTs 3- and 6-hours after stimulation labeled with G0-G1, S or G2M transcriptional states, by the expression of cell cycle related genes for each scRNAseq experiment.

**Supplementary Figure 7.**
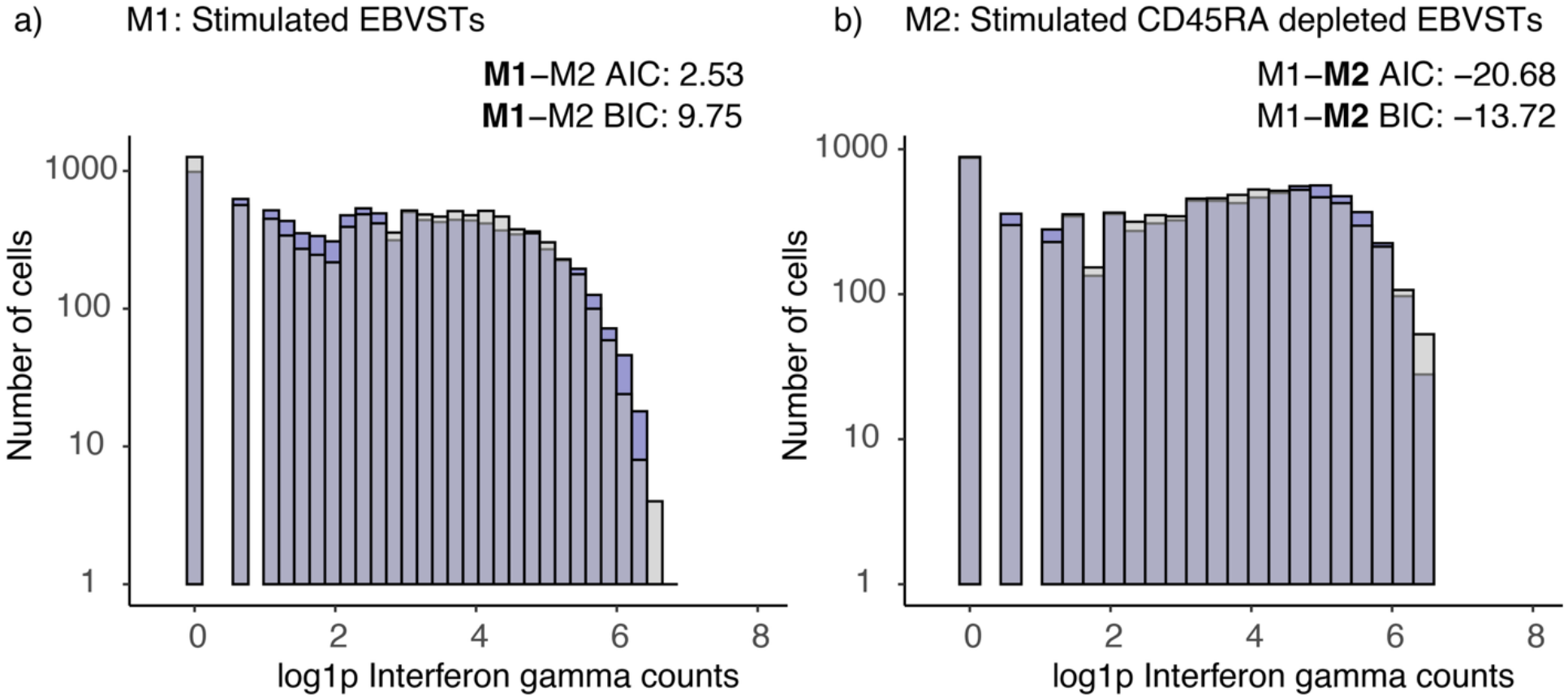
a) Log-log scale plot of the number of cells binned by log1p IFN-γ UMIs detected in peptide stimulated EBVSTs manufactured from PBMCs. Grey bins are the simulated data from the negative binomial model (M1 fit) by maximum likelihood. Purple bins are the experimental data. b) Log-log scale plot of the number of cells binned by log1p IFN-γ UMIs detected in peptide stimulated EBVSTs manufactured from RA-depleted PBMCs. Grey and purple bins are the same as shown in a).

**Supplementary Figure 8.**
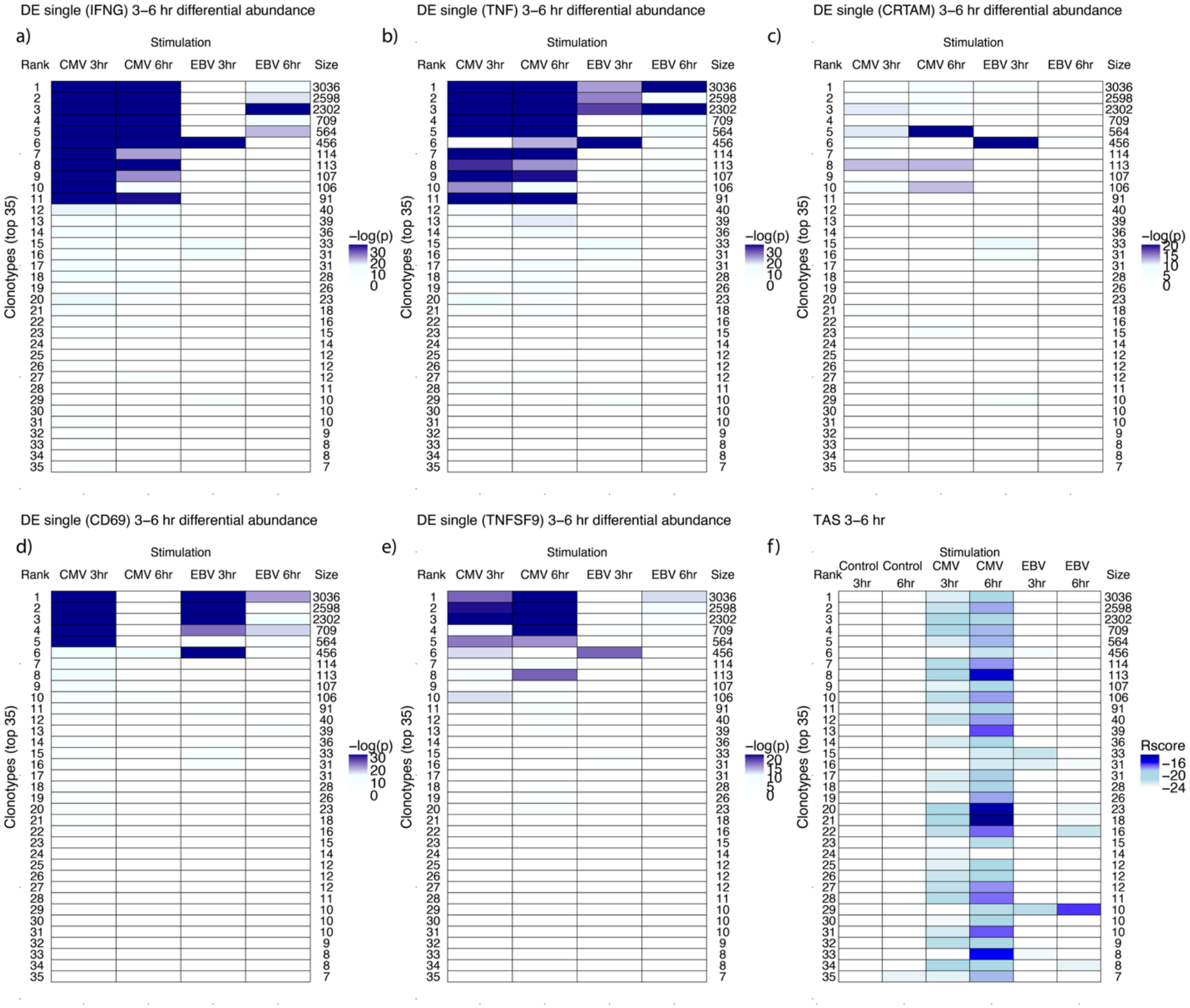
Classification of MVST top clonotypes following the application of DE single and the TAS. Plots a-e) the gradient scale is the significance, a greater value indicates the clonotype is predicted to be specific to the corresponding stimulating pepmix. f) The gradient scale is the TAS, a greater value indicates the clonotype is predicted to be specific to the corresponding stimulating pepmix. a) DEsingle IFN-γ, b) DEsingle TNF-α, c) DEsingle CRTAM, d) DEsingle CD69, e) DEsingle TNFSF9, f) TAS of MVSTs TCR activation genes against EBVST LMP2 specific activation reference data.

**Supplementary Figure 9.**
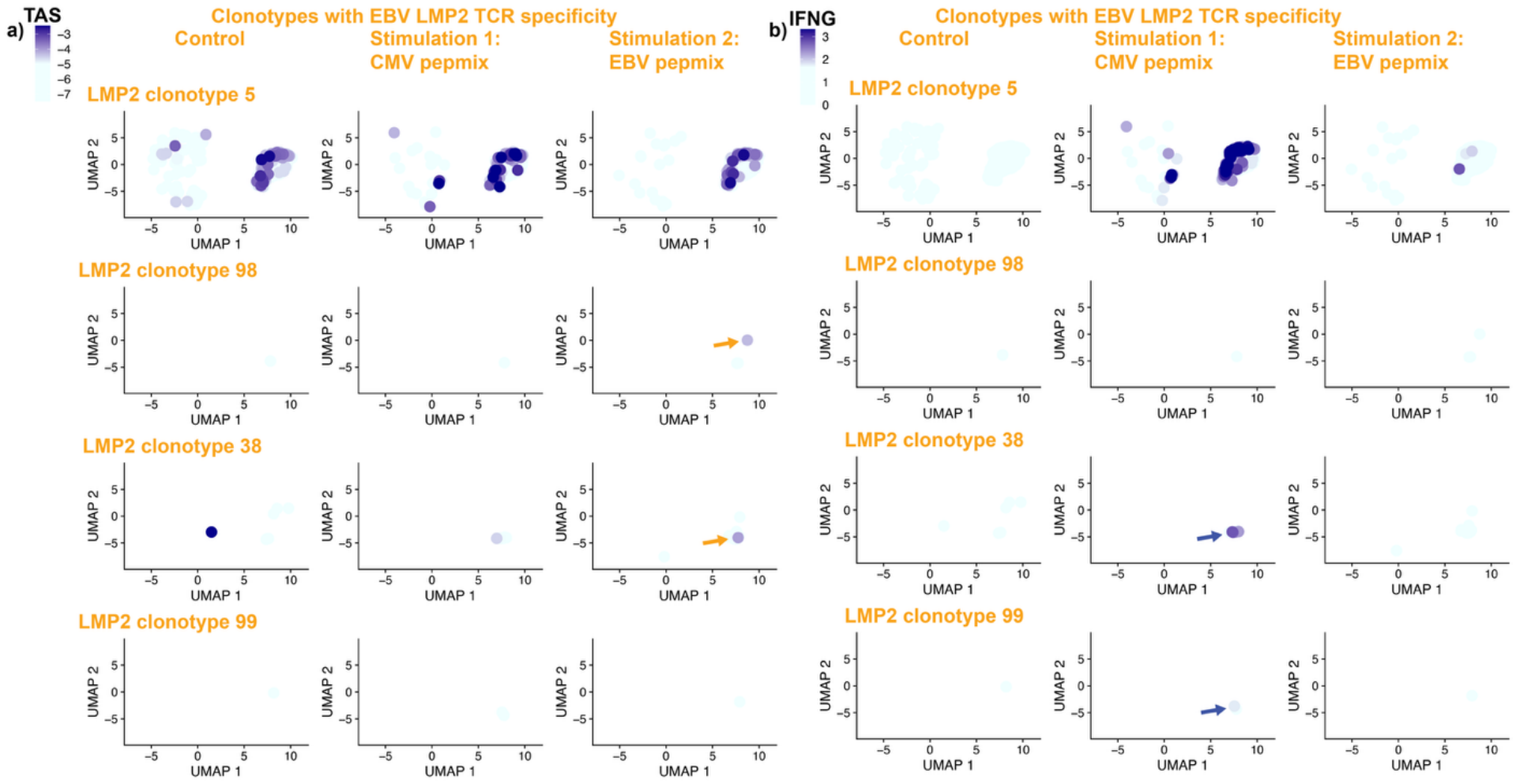
Comparison between the TAS per clonotype and log1p IFN-γ mRNA UMIs per clonotype for LMP2 specific TCR control samples and those activated by CMV and EBV pepmixes. a) Single cells expressing TCRs 5, 98, 38 and 99 projected with UMAP and colored by their TAS. b) Single cells expressing TCRs 5, 98, 38 and 99 projected with UMAP and colored by their mean log1p IFN-γ mRNA UMIs.

**Supplementary Figure 10.**
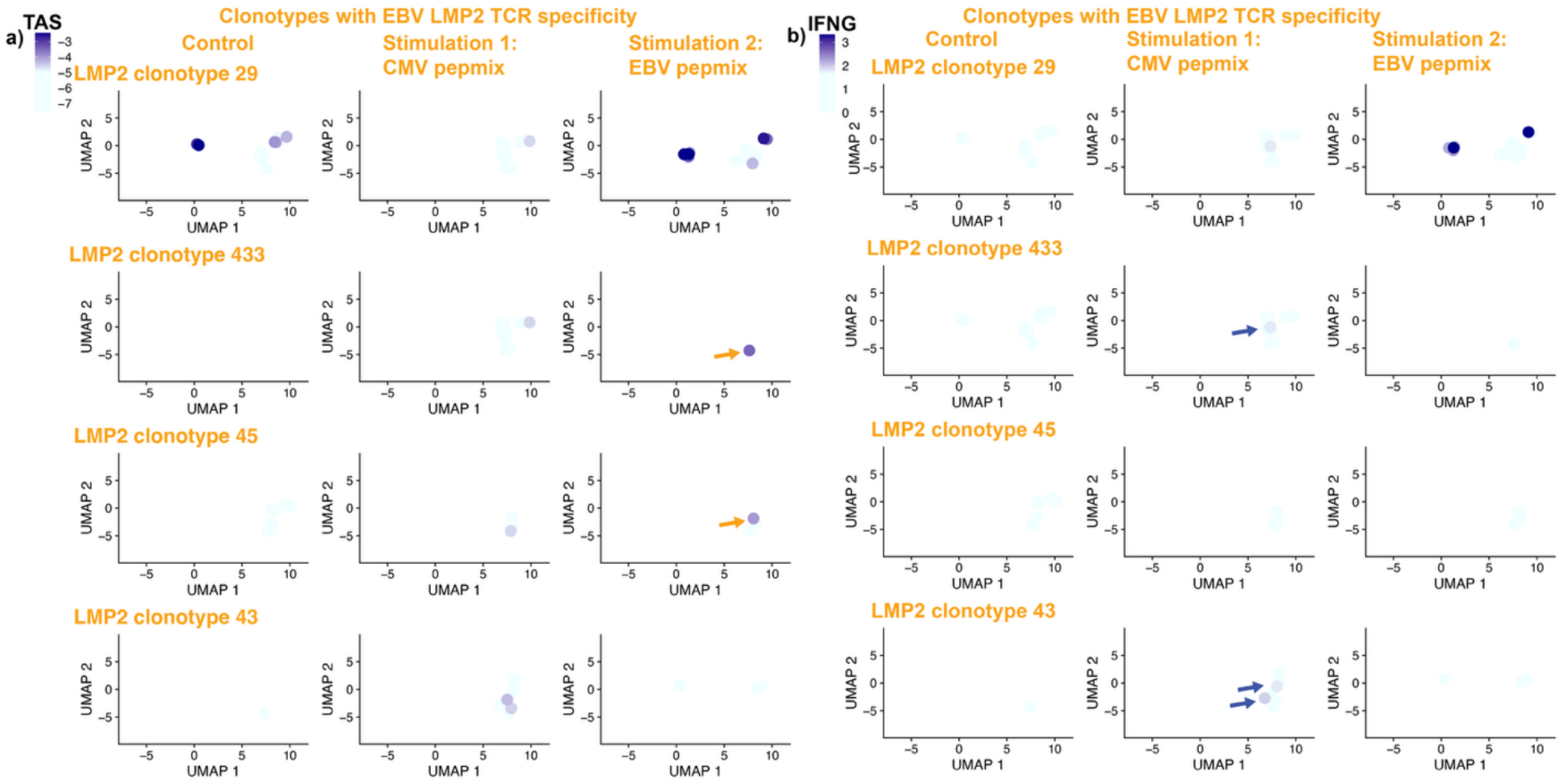
Comparison between the TAS per clonotype and log1p IFN-γ mRNA UMIs per clonotype for LMP2 specific TCR control samples and those activated by CMV and EBV pepmixes. a) Single cells expressing TCRs 29, 433, 45 and 43 projected with UMAP and colored by their TAS. b) Single cells expressing TCRs 29, 433, 45 and 43 projected with UMAP and colored by their mean log1p IFN-γ mRNA UMIs.

**Supplementary Figure 11.**
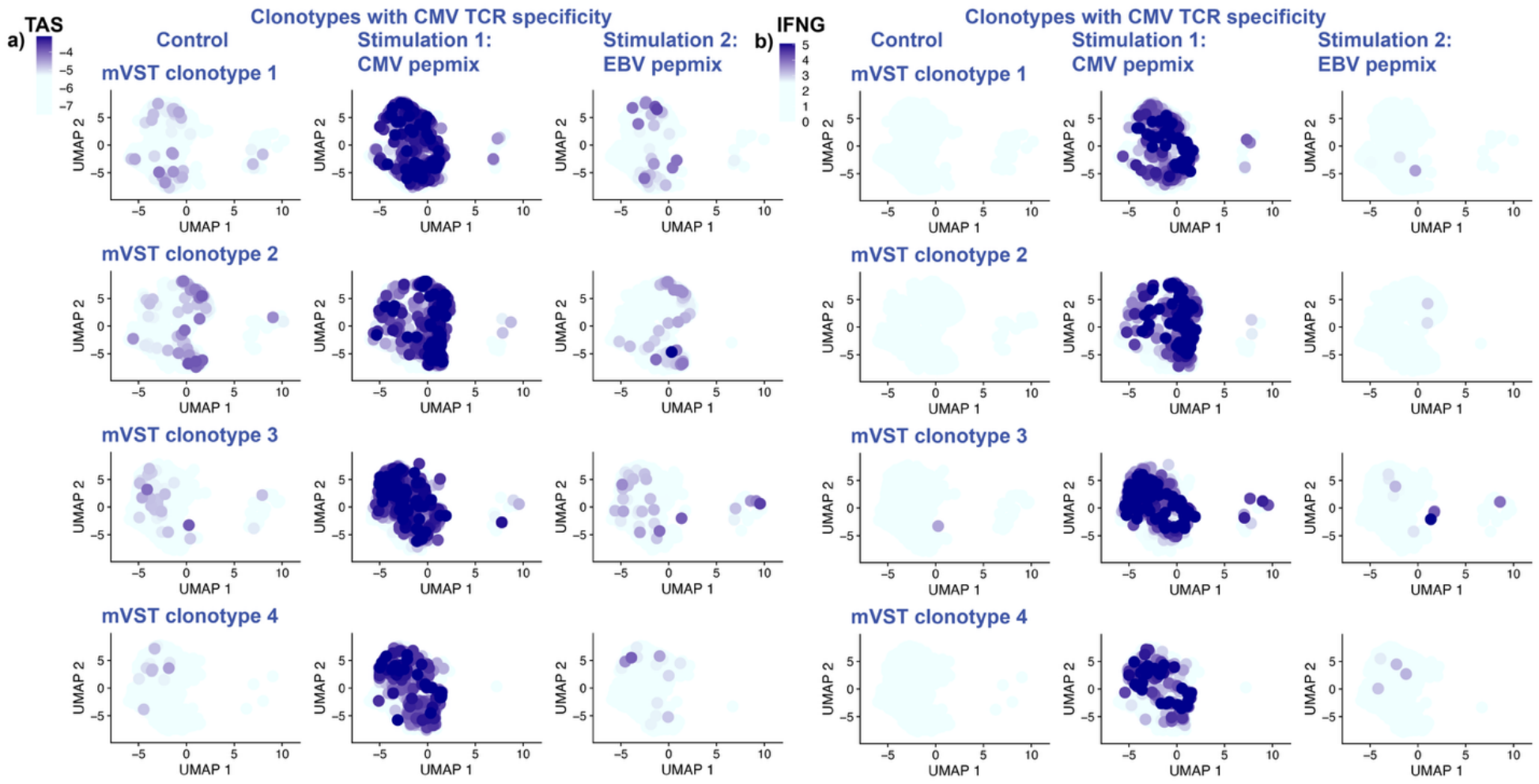
Comparison between TAS per clonotype and log1p IFN-γ mRNA UMIs per clonotype for Clonotypes with CMV IFN-γ reactivity. a) Single cells expressing TCRs 1, 2, 3 and 4 projected with UMAP and colored by their TAS. b) Single cells expressing TCRs 1, 2, 3 and 4 projected with UMAP and colored by their mean log1p IFN-γ mRNA UMIs.

**Supplementary Figure 12.**
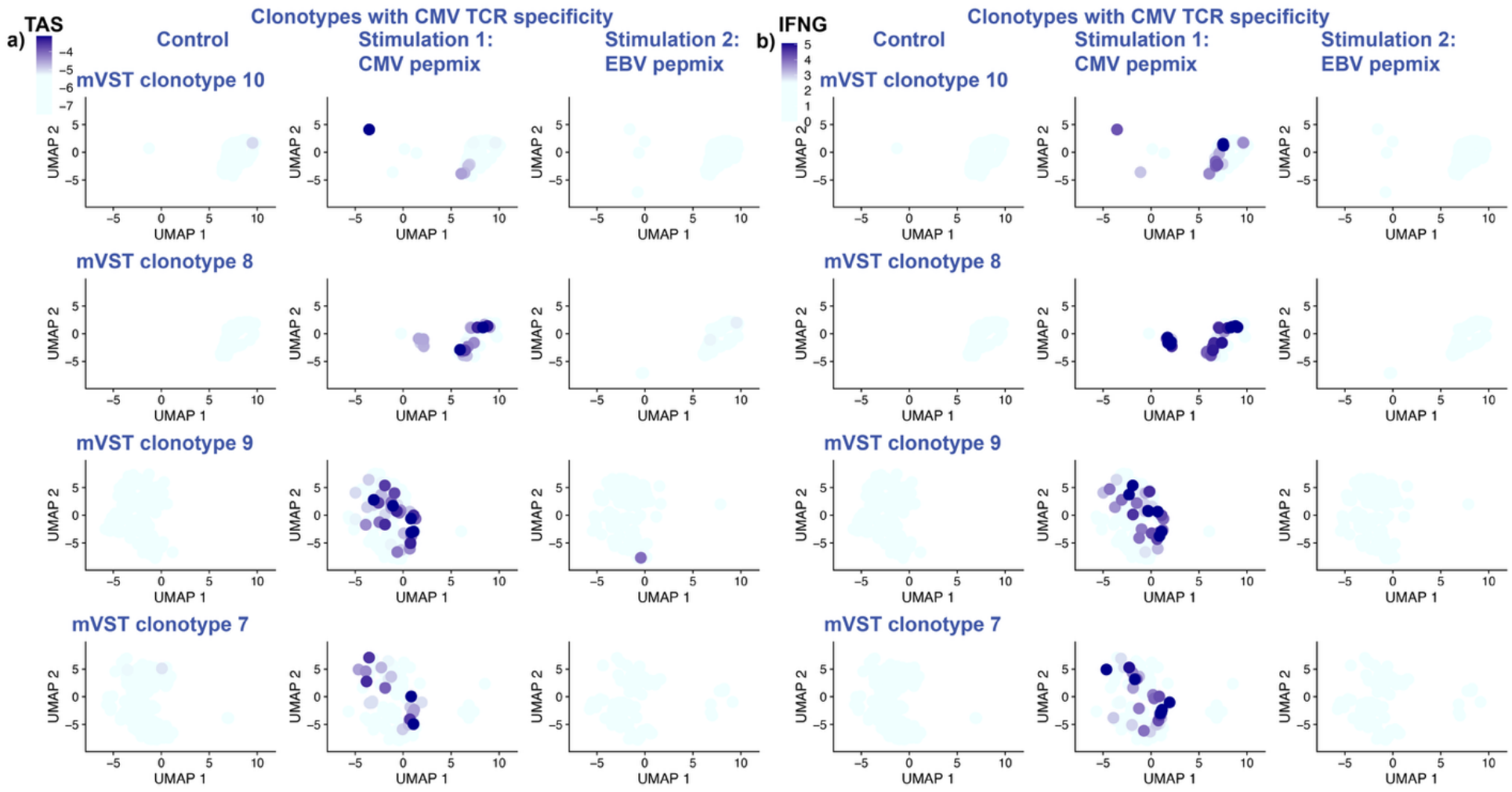
Comparison between TAS per clonotype and log1p IFN-γ mRNA UMIs per clonotype for Clonotypes with CMV IFN-γ reactivity. a) Single cells expressing TCRs 7, 8, 9 and 10 projected with UMAP and colored by their TAS. b) Single cells expressing TCRs 7, 8, 9 and 10 projected with UMAP and colored by their mean log1p IFN-γ mRNA UMIs.

**Supplementary Figure 13.**
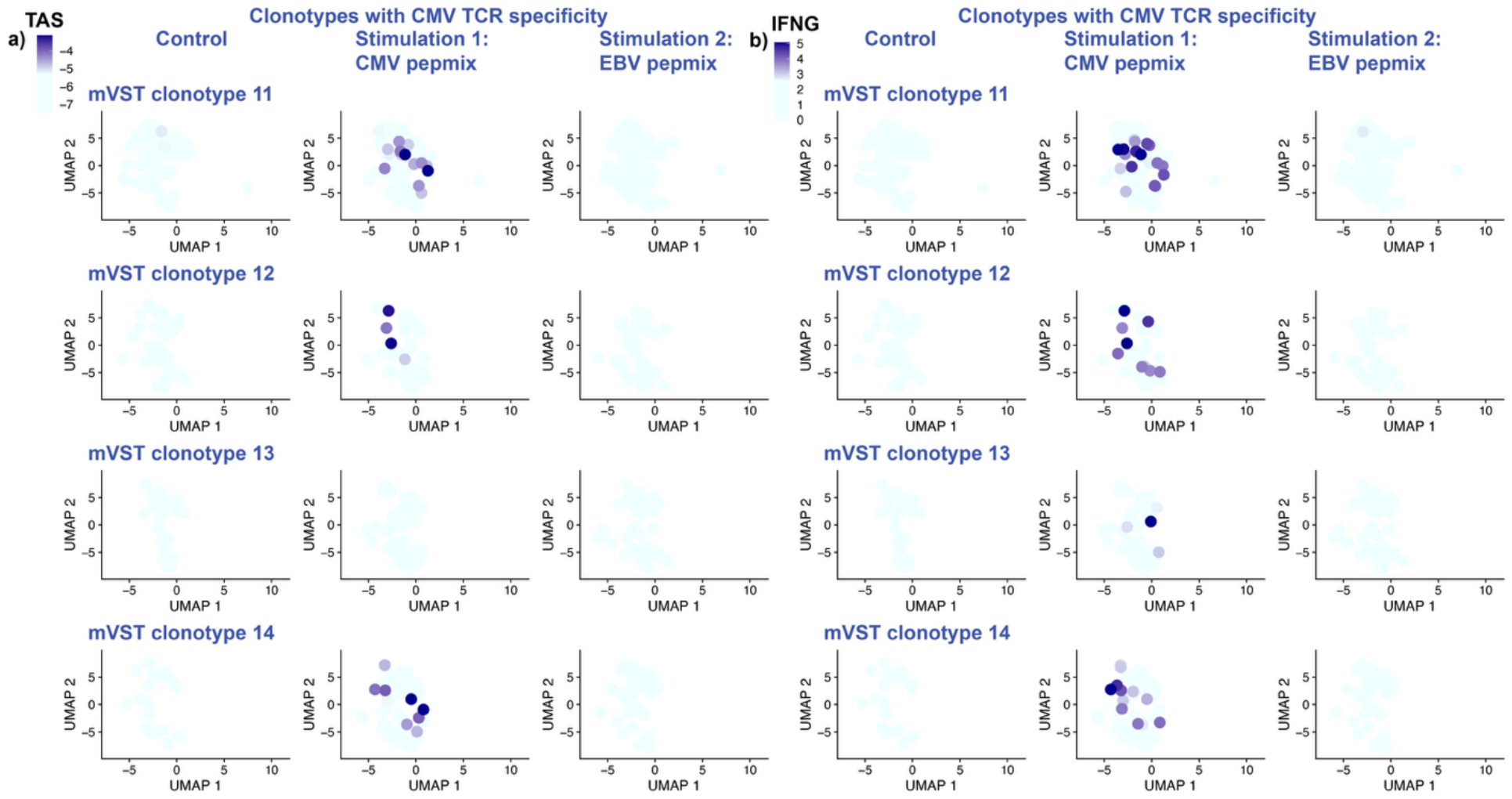
Comparison between TAS per clonotype and log1p IFN-γ mRNA UMIs per clonotype for Clonotypes with CMV IFN-γ reactivity. a) Single cells expressing TCRs 11, 12, 13 and 14 projected with UMAP and colored by their TAS. b) Single cells expressing TCRs 11, 12, 13 and 14 projected with UMAP and colored by their mean log1p IFN-γ mRNA UMIs.

**Supplementary Figure 14.**
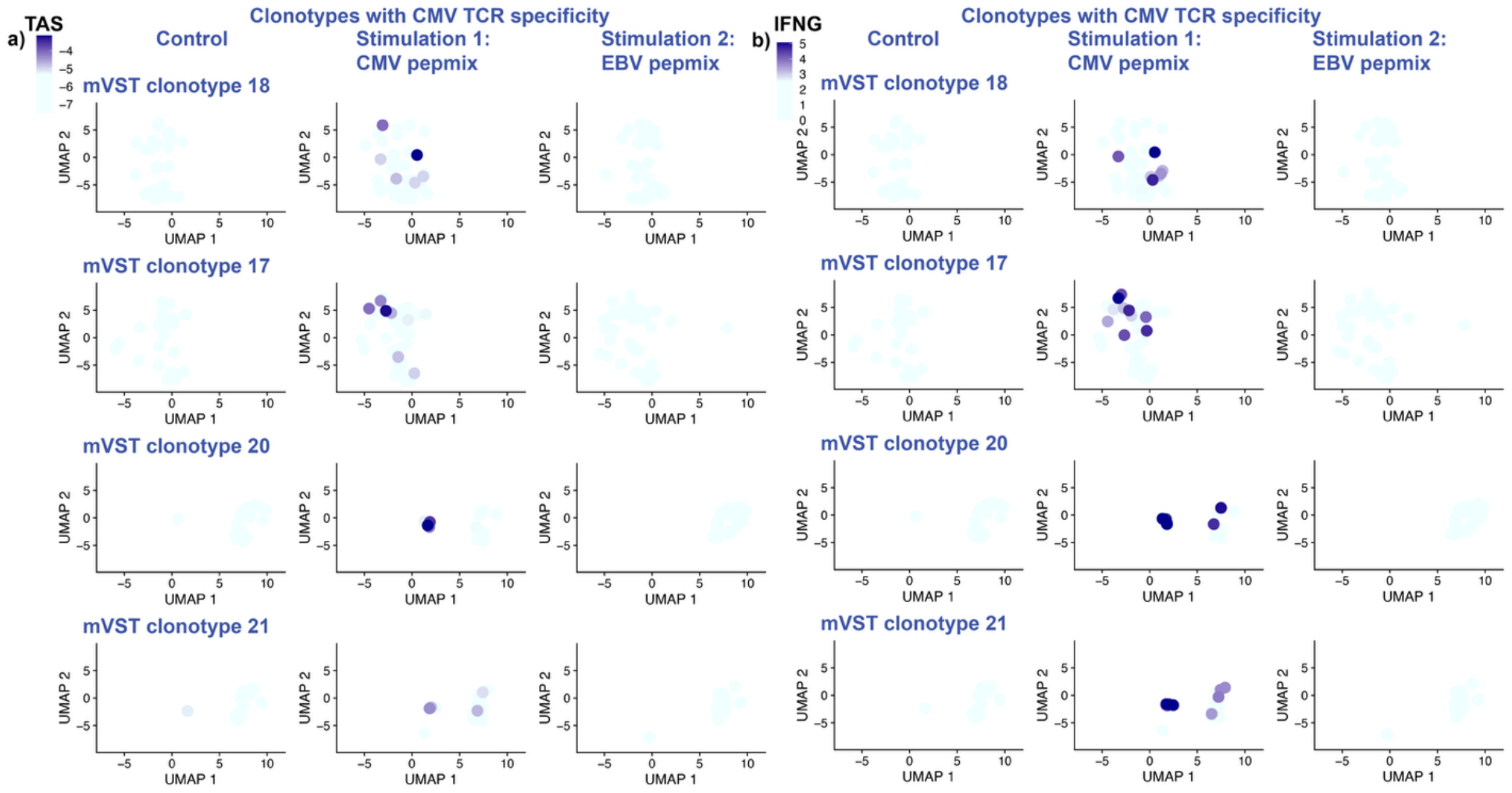
Comparison between TAS per clonotype and log1p IFN-γ mRNA UMIs per clonotype for Clonotypes with CMV IFN-γ reactivity. a) Single cells expressing TCRs 17, 18, 20 and 21 projected with UMAP and colored by their TAS. b) Single cells expressing TCRs17, 18, 20 and 21 projected with UMAP and colored by their mean log1p IFN-γ mRNA UMIs.

**Supplementary Figure 15.**
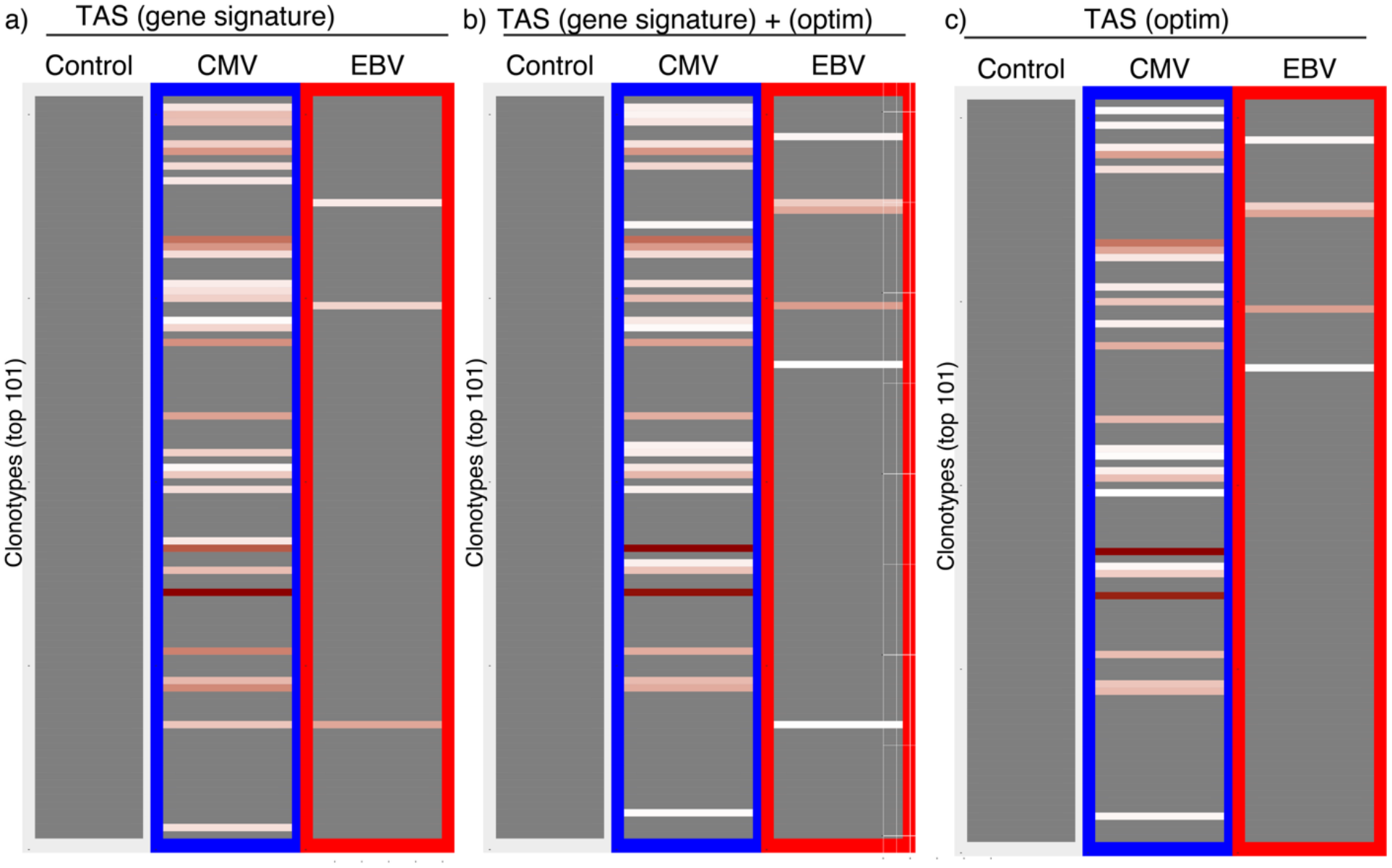
Summation of the TAS calculated using different gene signatures predicts different numbers of EBV specific clonotypes in MVSTs. a) TAS with gene signature alone, b) TAS based on the gene signature plus the TAS calculated using the genes RGCC, CCL4L2, TAGAP, FASLG and DUSP2. c) TAS calculated using the genes RGCC, CCL4L2, TAGAP, FASLG and DUSP2.

