## Supplementary Note for "Identification of genes that predict T cell receptor activation in single cells"

### Supplementary Note 1: Quality control and analysis of single cell RNA sequencing

Characteristics are defined by the gene expression of cells that are considered of interest because of their response to perturbation. The package contains import, annotation, expression, reference, genomics and classification functions and was used for quality control. Cells were selected based on the 5th and 95th quantiles of the total UMI counts and number of features detected per cell and cells with greater than 10 percent of features detected that are features contained in the mitochondrial genome were removed. CD4 and CD8 phenotypes were assigned to cells using a multi-mixture Gaussian model and clustering of cells containing at least one UMI detected from either the CD4, CD8A or CD8B genes. Cells without a CD4 or CD8 gene detected were left unclassified. The CD4-CD8 discrimination model followed the GMM-demux procedure for calculation of the posterior with the expectation maximization (EM) algorithm [14]. The original GMM-Demux was designed to find GEMs that contain cells from a particular sample. To develop a CD4-CD8 discrimination model, we adapted this approach so that it could be used to find cells $i$ with a particular phenotype by using the first principal component of the central log1p normalized CD8A, CD8B and CD4 PCA space to fit the multi-mixture model. Assuming that the distribution along PCA-1 can be decomposed into two phenotypes following Gaussian distributions $N_{high}(\mu_{high}^{\hat{l}}, \sigma_{high}^{\hat{l}})$ and $N_{low}(\mu_{low}^{\hat{l}}, \sigma_{low}^{\hat{l}})$, the probability of observing cell $x_i^{\hat{l}}$ with phenotype $\hat{l} = N_{high}$ can be computed with the following equation:

$$P(x_i \in \hat{l}) = P(Z_i^{\hat{l}} = \text{high}|x_i^{\hat{l}}) \prod_{l \neq \hat{l}} P(Z_i^{\hat{l}} = \text{low}|x_i^{\hat{l}}) \tag{1}$$

Where $Z_i^{\hat{l}} = \text{high}$ denotes the event that $x_i^{\hat{l}}$ originates from $N_{high}$.

Using this approach, clonotypes were assigned either CD4 or CD8 phenotype. A small percentage of cells contained at least one CD4 and CD8 transcript, however, on average, this was fewer than 1% across all scRNAseq MVST samples, as expected from clonotype selection [8]. To label cells with their CDR3 nucleic acid and amino acid sequences, the aocseq function CombineData was used and the cellranger contig annotations file was imported. In the case of multiple repeat scRNAseq samples, the clonotype UMIs were ranked and assigned to each cell based on the CDR3$\beta$ sequence. scRNAseq cell cycle regression analysis was performed by annotating each cell using Seurat's CellCycleScoring function and then performing a regression analysis on the cell cycle phases G2M and M prior to integration and cell clustering using Seurat v4. [1, 11]. To label cells as responsive or unresponsive, the SCTransform data was used to set a 97.5% upper residual of IFN-$\gamma$ intensity. Cells with IFN-$\gamma$ intensity at or above the control residuals were labelled as responsive.

### Supplementary Note 2: Review of the ZINB and NB models as appropriate models for estimating significant differences in within-clonotype mRNA abundance

To predict changes in IFN-$\gamma$ UMI abundance between control and stimulated samples, the zero-inflated negative binomial model (ZINB) that describes the read counts and excessive zeros in scRNAseq data was used to model the control and stimulated observed data. The ZINB describes the UMI counts based on the following distribution:

$$P(N_g = n|\theta, r, p) = \theta I(n = 0) + (1 - \theta) f_{NB}(r, p) \tag{2}$$

Here, $\theta$ is the proportion of constant zeros and $r$ and $p$ are the shape and size parameters of the negative binomial distribution as defined by Miao *et al.,* [10]. A hypothesis test that detects a significant difference between two ZINB distributions can then be constructed using the Likelihood ratio test with $\chi^2$ statistic that is calculated with the ratio of the unconstrained to constrained ZINB distributions [10].

There is some debate about the context and appropriateness of the zero-inflation term that is added to the ZINB model. The use of zero inflation could exacerbate the problems associated with over-fitting [7, 12]. Therefore, to assess the suitability of using the zero inflation term, we compared the maximum likelihood estimation (MLE) for the NB and ZINB model using scRNAseq IFN-$\gamma$ UMI count data from EBVSTs manufactured from whole PBMC and EBVSTs manufactured from RA-depleted EBVSTs. The M1=NB model was tested for goodness of fit compared to the M2=ZINB model using the AIC and BIC [2, 13]. The AIC and BIC are defined below:

$$AIC = 2k - 2ln(\hat{L}) \tag{3}$$

$$BIC = kln(n) - 2ln(\hat{L}) \tag{4}$$

$k$ is the number of parameters used for the model, which is 2 for the NB and 3 for the ZINB and $\hat{L}$ is the maximum likelihood of the model. The difference in the AIC and BIC between each model fit M1 and M2, determines the model with the better fit. Since the best model fit of EBVSTs manufactured from PBMCs was the NB and the best model fit for EBVSTs manufactured from RA-depleted EBVSTs was the ZINB (Supplementary Figure 7) and the fit for each clonotype for the MVST data fell between the two model choices (Supplementary Notes Table 1), we used DEsingle with the ZINB model for clonotype classification.

| Clonotype | AIC: M1-M2 | BIC: M1-M2 | Best fit |
| --- | --- | --- | --- |
| 1 | 14 | 20 , 2.44 | M1 |
| 2 | 14 | 20 , 2.44 | M1 |
| 3 | 14 | 20 , 2.44 | M1 |
| 4 | 14 | 20 , 2.44 | M1 |
| 5 | 14 | 20 , 2.44 | M1 |
| 6 | 14 | 20 , 2.44 | M1 |
| 7 | 14 | 20 , 2.44 | M1 |
| 8 | 14 | 20 , 2.44 | M1 |
| 9 | -4 | -18, 2.44 | M2 |
| 10 | 14 | 20 , 2.44 | M1 |
| 11 | 14 | 20 , 2.44 | M1 |
| 12 | 14 | 20 , 2.44 | M1 |
| 13 | 14 | 20 , 2.44 | M1 |
| 14 | -4 | -18 , 2.44 | M2 |
| 15 | 14 | 20 , 2.44 | M1 |
| 16 | -4 | -18 , 2.44 | M2 |

**Supplementary Notes Table 1:** Table of the difference in AIC and BIC between models M1 and M2 for the top 16 MVST clonotypes at 3- hours after stimulation.

### Supplementary Note 3: A TCR activation response score (TAS) for T cell classification

To generate the reference matrix $\bar{\bar{A}}$ for calculation of the TAS, cells were selected from LMP-2 specific EBVSTs activated by their cognate antigen. scRNAseq of EBVSTs manufactured from PBMC and RA-depleted PBMC was performed 3- hours after the cells were activated by their cognate peptides

PYL and TYG. Clonotypes were selected from the bulk scRAseq EBVST scRNAseq data by their TCR sharing of the CDR3 nucleic acid sequences with tetramer selected PYL and TYG specific clonotypes. Cells were then further selected based on the high expression of a subset (5 for the mVSTs, 4 for the TA-antigens and 1 for the smaller set of genes RGCC, CCL4L2, TAGAP, FASLG and DUSP2 used in figure 4) of the signature genes expressed at an intensity greater than the 99th percentile of the expression within the whole sample (see the code provided zenodo 10.5281/zenodo.20458162). The normalized expression of the signature genes in these cells was then multiplied by a scale factor to account for variable expression between samples. This scale factor was chosen based on the overall intensity of the signature genes in the samples being compared to the reference. If set too low then the samples being compared to the reference will have much higher expression of the signature genes in the reference. The TAS was then calculated as minus one times the Mahalanobis distance of each single cell's normalized signature gene expression from the reference data. The Mahalanobis distance is a popular measure of the distance between a point and distribution, popularized in genetics by the application to compare pairwise genetic traits [4, 3] and later adapted for bulk and single cell gene expression network analysis [6, 5]. For each single cell, $\bar{x}_i$ from the test dataset, the TAS $R_i$ was calculated with the following equation:

$$R_i = -1 * \sqrt{(\bar{x}_i - \bar{\mu})\bar{\bar{Q}}(\bar{x}_i - \bar{\mu})} \tag{5}$$

Where $\bar{\bar{Q}}$ is the inverse correlation matrix of the reference matrix $\bar{\bar{A}}$. The accuracy of the Mahalanobis distance to identify TCR activation was compared to other taxi-cab and Euclidean distances and an Isolation Forest algorithm. The isolation forest, followed the approach of Liu, [9], except for the use of the gene with the highest kurtosis for subsample splitting. This was used to build an ensemble of trees for the reference matrix $\bar{\bar{A}}$ and each single cell $\bar{x}_i$ from the test dataset. The isoForest algorithm identifies similar gene expression by tree length. Anomalies are instances that have short average path lengths on the trees. Subsequently, to identify TCRs expressed on activated cells, we used the average path length across all cells in a clonotype. The greater the average path length of a clonotype, the more similar the gene expression of the clonotype is to the reference data $\bar{\bar{A}}$.

[7] Ruochen Jiang. Statistics or biology: the zero-inflation controversy about scRNA-seq data. *Genome Biology*, 2022.

[8] Guo Ya Cui Xiaokai Pallikonda Husayn A. Horková Veronika Wang Yi-Fang Gil Sara Ruiz Rodriguez-Esteban Gustavo Robles-Rebollo Irene Bruno Ludovica Georgieva Radina Patel Bhavik Elliott James Dore Marian H. Dauphars Danielle Krangel Michael S. Lenhard Boris Heyn Holger Fisher Amanda G. Štěpánek Ondřej Merkenschlager Matthias Karimi, Mohammad M. The order and logic of CD4 versus CD8 lineage choice and differentiation in mouse thymus. *Nature Communications*, 2021.

[9] Fei Tony Liu, Kai Ming Ting, and Zhi-Hua Zhou. Isolation forest. In *2008 Eighth IEEE International Conference on Data Mining*, pages 413–422, 2008.

[10] Zhun Miao, Ke Deng, Xiaowo Wang, and Xuegong Zhang. Desingle for detecting three types of differential expression in single-cell rna-seq data. *Bioinformatics*, 34(18):3223–3224, 04 2018.

[11] Nestorowa S. A single-cell resolution map of mouse hematopoietic stem and progenitor cell differentiation. *Blood.*, 2016.

[12] Rahul Satija. Normalization and variance stabilization of single-cell RNA-seq data using regularized negative binomial regression. *Genome Biology*, 2019.

[13] David J. Spiegelhalter, Nicola G. Best, Bradley P. Carlin, and Angelika Van Der Linde. Bayesian measures of model complexity and fit. *Journal of the Royal Statistical Society Series B: Statistical Methodology*, 64(4):583–639, 10 2002.

[14] Hongyi Xin. GMM-Demux: sample demultiplexing, multiplet detection, experiment planning, and novel cell-type verification in single cell sequencing. *Genome Biology*, 2020.
